# IDPAnneal - a physics-guided generative AI framework for temperature-dependent conformational ensembles of intrinsically disordered proteins

**DOI:** 10.64898/2026.12.09.772677

**Authors:** Azamat Rizuan, Suemin Lee, Akashnathan Aranganathan, Priyanka Joshi, Pratyush Tiwary

## Abstract

Intrinsically disordered proteins and regions (IDPs) make up a large fraction of the proteome, are central to signaling, transcriptional regulation, and biomolecular condensate formation, and are involved in disease. These diverse functions arise not from a single structure but from heterogeneous conformational ensembles that reorganize with their environment. Predicting and understanding such environment-dependent ensembles in atomic resolution for IDPs has been challenging for experiments, deep learning and physics based simulations. Here we introduce IDPAnneal, a physics-guided generative framework for predicting temperature-dependent, state-resolved atomistic ensembles from sequence. Using short, unconverged multi-temperature molecular dynamics simulations that reveal the accessible states, IDPAnneal learns how their Boltzmann populations shift with temperature, generates atomistic ensembles at temperatures not explicitly sampled during training, and reduces post-sampling computational cost by more than 500-fold. Across four IDPs spanning a broad range of sequence lengths and temperature responses, IDPAnneal recovers free-energy landscapes, global chain dimensions, and transient helical structure, while correcting state populations estimated from short training trajectories to reproduce those observed in substantially longer validation simulations. By resolving metastable states and their atomistic structures, the framework further reveals microscopic mechanisms that are obscured by ensemble-averaged observables alone. Although demonstrated here for temperature, the same strategy can be extended to pH, ionic strength, post-translational modifications, and other environmental variables, providing a route toward condition-specific atomistic ensembles for understanding IDP function, disease mechanisms, and therapeutic design.

## Introduction

Structural biology has long been guided by the classical *sequence–structure–function* paradigm,^1^ in which a protein’s amino acid sequence encodes its folded native structure, and that structure determines its biological function. This framework has been highly successful for folded proteins, whose behavior can often be described by a dominant native conformation and fluctuations around it. However, a substantial fraction of the proteome does not conform to this native-state-centered view.^2,3^ Intrinsically disordered proteins and intrinsically disordered regions, referred to hereafter collectively as IDPs, do not adopt a single well-defined structure.^4,5^ Instead, they populate heterogeneous ensembles of rapidly interconverting conformations, with dynamics spanning nanoseconds to microseconds and, for some transitions, much longer. These ensembles are commonly quantified through ensemble averages or distributions of thermodynamic observables spanning global properties—such as radius of gyration (*R_g_*), end-to-end distance (*R_e_*_2_*_e_*), and asphericity—and local properties, such as secondary structure properties (e.g., *α*-helix, *β*-strand, and polyproline II) and inter-residue distances, which together reflect chain compaction and the presence of transient secondary structure and long-range contacts. ^4,5^ Accounting for these ensembles better captures how sequence-encoded molecular properties give rise to biological function.^6–12^ IDPs are therefore more appropriately understood through a *sequence–ensemble–function* framework.^4,5^

Adding to the richness and the complexity of the problem, the conformational ensemble of an IDP is also strongly shaped by its environment.^4,13,14^ Changes in temperature, pH, ionic strength, molecular crowding, ligand binding, or post-translational modifications can alter chain dimensions, shift secondary-structure populations, and reshape contact patterns. Thus, an IDP ensemble is not a fixed property of sequence alone, but a property of sequence in a specific environmental context. This context dependence is central to IDP function in cells, including molecular recognition, signaling, and biomolecular condensate formation.^4,15^ Environmental perturbations can also shift IDPs from functional regulation toward aberrant assembly, contributing to diseases such as neurodegeneration and cancer.^16–19^ A central challenge is therefore to characterize the context-dependent conformational ensembles of IDPs under specific environmental conditions.

Experimental methods provide essential perspectives on IDP conformational ensembles.^5,20^ NMR spectroscopy provides residue-level information on local structure and dynamics through chemical shifts, scalar couplings, residual dipolar couplings, and spin relaxation, while paramagnetic relaxation enhancement reports on transient long-range contacts; ^21^ ^13^C-detected experiments further extend these measurements to proline-rich and highly charged sequences that are challenging for conventional ^1^H-detected NMR;^22,23^ SAXS reports global dimensions and shape; ^24^ single-molecule FRET can resolve distance distributions and sub-populations;^25,26^ and circular dichroism provides information on secondary-structure content.^27^ Yet these measurements typically report averaged views of the underlying conformational distribution.^28^ Turning such data into full structural ensembles requires computational modeling that connect candidate ensembles to measured observables. For this reason, the field has increasingly moved toward integrative strategies that combine experiment with simulation.^5,20^

In principle, all-atom molecular dynamics (MD) simulations in explicit solvent can generate IDP conformational ensembles at atomistic resolution.^29^ Recent optimization of all-atom force fields for disordered proteins has improved their ability to reproduce global dimensions and secondary-structure propensities. ^30–33^ However, all-atom simulations remain computationally expensive for exploring heterogeneous IDP landscapes, even with enhanced sampling methods.^34–37^ Coarse-grained (CG) models reduce this cost by lowering the number of degrees of freedom.^38^ Residue-level CG force fields such as HPS,^39^ CALVADOS,^40^ and Mpipi^41^ are widely used to simulate IDPs and larger assemblies, including biomolecular condensates, that are difficult to study with all-atom MD alone.^42,43^ However, these single-bead-per-residue models can miss important IDP features, such as transient secondary and long-range contacts.^42,44,45^ Their ability to capture changes driven by temperature, pH, or other environmental variables also remains limited. ^42^ Furthermore, strictly speaking a CG model is a free energy or potential of mean force valid only at the particular environmental conditions at which it was fit; developing temperature-transferable CG models remains an active area of research.^46–49^ Thus, coarse-grained IDP models can capture important sequence-dependent trends, but they do not fully replace atomistic simulations to obtain environment-resolved structural ensembles.

Deep learning has separately revolutionized protein structure prediction, particularly for folded proteins.^50^ Models such as AlphaFold exploit accumulated structural data and evolutionary information encoded in multiple sequence alignments (MSAs) to predict stable three-dimensional structures with high accuracy.^50^ However, IDPs are underrepresented in the structural datasets used to train these models, limiting their ability to learn the conformational heterogeneity characteristic of disordered proteins. Moreover, their central objective—predicting a single most probable structure—is fundamentally mismatched with IDPs that lack a native state.^51^

Recent work has begun to move beyond single-structure prediction toward ensemble generation. MSA-perturbation extensions of AlphaFold^52–55^ and approaches coupling structure prediction with physics-based sampling^56,57^ have advanced conformational ensemble generation for folded proteins,^58^ alongside ensemble-focused models such as BioEmu,^59,60^ AlphaFlow, and ESM-Flow.^61^ For IDPs specifically, generative models have also emerged;^62–71^ because experimental structural data for IDPs remains scarce, these models instead rely on coarse-grained and all-atom implicit-solvent MD data, and so inherit their limitations as discussed above. More fundamentally, transferability across environments is rarely built in across the above-mentioned AI-based methods: an accurate ensemble under one condition does not by itself teach a model how that ensemble reorganizes as temperature, ionic strength, or solvent composition change. Generating the environmental breadth of data needed to learn such transferability directly remains impractical for the reasons noted above, leaving most structure-prediction and ensemble-generation models implicitly restricted to a fixed, standard set of conditions rather than explicitly context-dependent. Condition-dependent ensemble prediction is only beginning to emerge. STARLING demonstrated ionic-strength-dependent ensemble generation for IDPs using coarse-grained MD data generated for tens of thousands of IDP sequences at discrete salt concentrations,^66^ while aSAMt incorporated temperature conditioning using the public mdCATH database, which contains temperature-dependent MD simulations for thousands of folded protein domains.^72^ However, it remains an open problem to generate atomic resolution, environmentally resolved ensembles for generic IDPs.

We hypothesize that this challenge can be addressed with a multi-pronged approach that combines the complementary strengths of AI and MD simulations with the extrapolative power of statistical physics. As recently demonstrated for the challenging problem of RNA structure prediction,^73–75^ such an approach can recover the governing physics from short, computationally tractable MD simulations rather than requiring dense sampling across every condition of interest. Such a framework should also be able to incorporate any available experimental observables at arbitrary lengths and timescales, yielding a framework that predicts all-atom-resolution structural ensembles directly from sequence and environmental context alone, while improving those predictions with experimental data when it exists.

As a step towards this vision, here we introduce **IDPAnneal**, a physics-guided generative AI framework for the efficient and accurate prediction of temperature-dependent, state-resolved atomistic conformational ensembles of IDPs from sequence. IDPAnneal builds on two complementary advances: AF2-RAVE,^56,57^ which combines conformational hypothesis generation through AI-based structure prediction with the State Predictive Information Bottleneck (SPIB)^76^—a deep learning method that learns low-dimensional reaction coordinates by retaining the dynamical information most relevant for predicting future metastable states—to guide physics-based enhanced sampling; and Thermodynamic Maps (TM),^73,77^ a score-based generative framework for learning how equilibrium ensembles evolve across thermodynamic conditions. Similar ideas have been previously combined in an effective manner in RNAnneal,^74^ which uses TM as the core method to thermodynamically rank candidate RNA structures, demonstrating the ability to learn the rugged, glassy folding landscapes characteristic of RNA. Like RNA, IDPs populate rugged, multi-basin energy landscapes.^78^ Yet, unlike RNA, whose conformational space is constrained by discrete base-pairing interactions,^79^ IDP ensembles emerge from weak, transient, and multivalent interactions that are delicately sensitive to the surrounding environment,^4,80^ making their prediction fundamentally challenging.

IDPAnneal proposed in this work is an end-to-end framework for predicting temperature-dependent, state-resolved IDP ensembles (Figure 1). The workflow proceeds in five stages. First, a suite of physics– and AI-based methods, including CALVADOS2/HPS-SS^81,82^ and AF2-rMSA,^52^ generates a broad pool of candidate structures that, irrespective of their individual physical fidelity, collectively span diverse regions of the rugged IDP energy landscape. Any new methods developed by the community can be added to this suite. Second, these structures are clustered using inter-residue C*β* distances and global structural descriptors to select a compact set of representative conformations. Third, each representative seeds short multi-temperature all-atom MD simulations that broaden access to otherwise poorly sampled basins and provide the thermodynamic contrast needed to learn temperature-dependent state populations. Fourth, features extracted from these simulations are used to train SPIB, which identifies the metastable states underlying the ensemble and approximates the relevant slow degrees of freedom for conformational change. The generative model, TM, is trained in this low-dimensional latent space as opposed to being trained in high-dimensional coordinates, as this allows for significant computational efficiency. Finally, the learned TM model can generate samples at arbitrary temperatures, which we backmap to fully atomistic structures, yielding thermodynamically weighted, state-resolved ensembles at out-of-distribution temperatures while also enhancing sampling at the temperatures used for training. Mapping low-dimensional latent representations back to molecular configuration space is itself an active area of research, ^83,84^ and any suitable reconstruction approach can be used within the IDPAnneal workflow.

**Figure 1:**
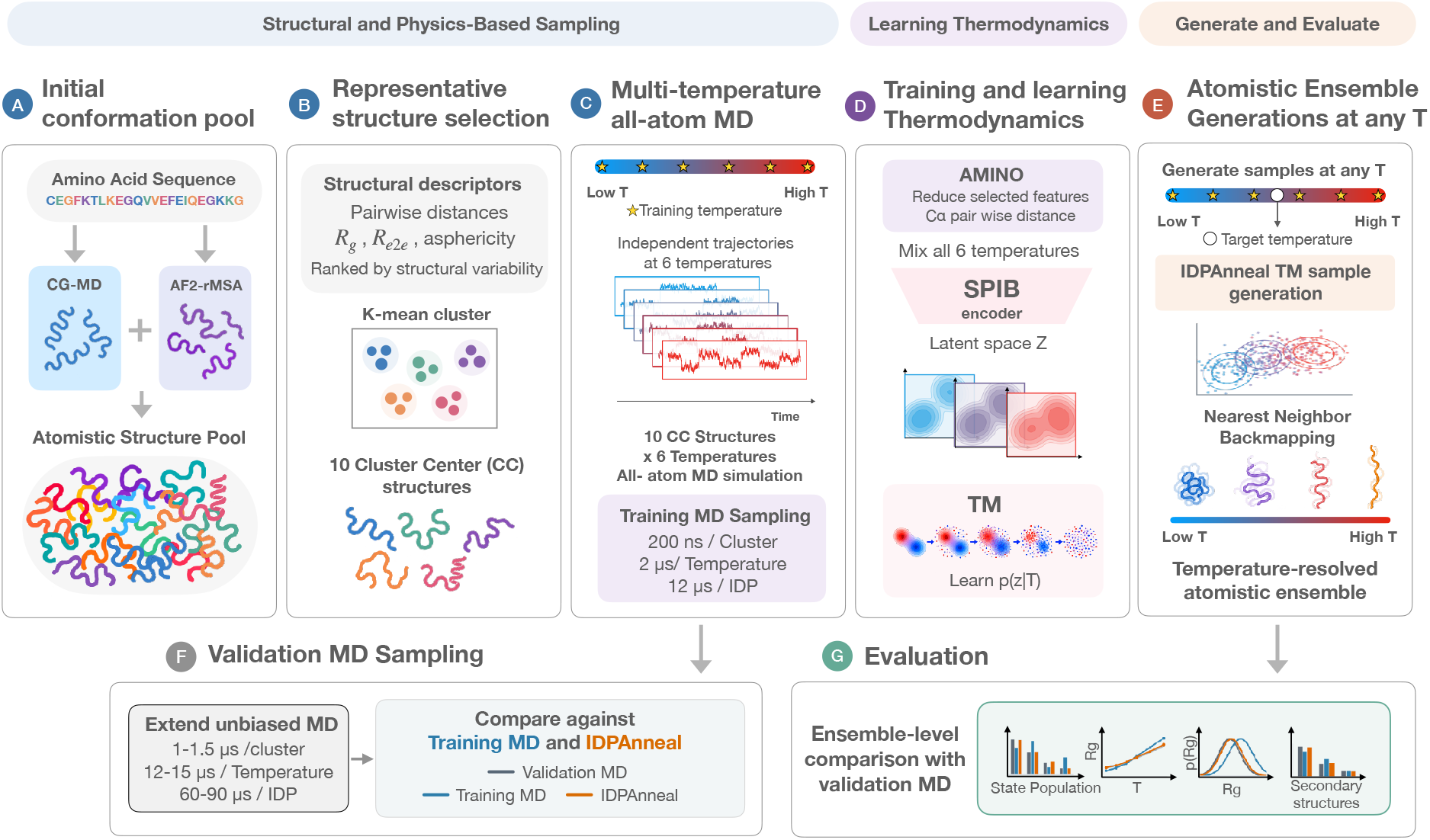
**Overview of the IDPAnneal workflow (A) Initial conformation pool.** A diverse set of candidate conformations is generated from the amino-acid sequence using complementary physics– and AI-based approaches, here coarse-grained MD^81,82^ and AF2-rMSA.^52^ **(B) Representative structure selection.** Candidate structures are characterized using global and pairwise structural descriptors and clustered to select 10 representative conformations spanning the structural diversity of the pool. **(C) Multi-temperature all-atom MD.** Each representative conformation seeds independent, unbiased all-atom MD simulations at six temperatures. The first 200 ns from each trajectory constitute the training data, yielding 2 *µ*s of aggregate sampling per temperature and 12 *µ*s per system. **(D) Training and learning thermodynamics.** Multi-temperature trajectories are pooled for thermodynamic learning. AMINO^85^ removes redundant structural features, SPIB^76^ learns a low-dimensional latent representation and metastable-state decomposition, and TM^73^ learns the temperature-dependent probability distribution, *p*(*z*|*T*), over this latent space. **(E) Atomistic ensemble generation at any temperature.** The trained TM generates samples at any target temperature, including temperatures not explicitly used for training. Generated latent samples are mapped to representative atomistic MD configurations by nearest-neighbor backmapping, producing temperature-resolved, thermodynamically weighted atomistic ensembles. **(F)** The same all-atom trajectories are extended to 1–1.5 *µ*s per representative conformation to provide a longer-sampling validation reference. **(G)** IDPAnneal and the short training MD are evaluated against these extended trajectories using metastable-state populations, global chain dimensions and their distributions [*R_g_* and *P* (*R_g_*)], and residue-resolved secondary structure. Abbreviations: rMSA, reduced multiple sequence alignment; CGMD, coarse-grained molecular dynamics; MD, molecular dynamics; AMINO, Automatic Mutual Information Noise Omission; SPIB, State Predictive Information Bottleneck; TM, Thermodynamic Maps.

We evaluate IDPAnneal on four IDP systems spanning diverse sequence compositions, chain lengths, and temperature-dependent ensemble behavior. We first show that IDPAnneal learns temperature-dependent free-energy landscapes and recovers metastable-state populations from short, unbiased simulations, reproducing the distributions observed in substantially longer validation MD while also truthfully backmapping the learned states to fully atomistic structures. To establish the accuracy of IDPAnneal, we show that these learned ensembles recover temperature-dependent global chain dimensions and their full distributions, followed by local, residue-resolved secondary-structure changes. Finally, we use the state-resolved atomistic representation to provide a mechanistic interpretation of temperature-dependent changes in ensemble-level observables. Together, these results establish IDPAnneal as a physics-guided AI framework for generating temperature-dependent atomistic ensembles from short simulations while recovering statistics observed only after substantially longer MD, thereby reducing the computational cost required to characterize IDP behavior and enabling efficient generation of high-resolution atomistic ensembles at temperatures not explicitly sampled during training. Although we focus here on temperature, the central framework can be extended to other biologically relevant perturbations, including pH, ionic strength, and post-translational modification.^77^

## Results and Discussion

### Overview of the IDPAnneal workflow

IDPAnneal is a modular framework designed to generate temperature-dependent atomistic ensembles of IDPs (Figure 1), consisting of five modules, each handling a specific stage of the workflow (see Methods for details).

The first module, named **Initial conformational pool generation**, constructs a diverse pool of over a thousand candidate IDP conformations, drawn primarily from coarse-grained MD using CALVADOS2^81^ or HPS-SS,^82^ backmapped to all-atom resolution^86^–an approach that is both computationally efficient and reasonably reliable for generating starting configurations for disordered proteins. Additional coarse-grained MD methods or backmapping approaches can be added at this stage to increase the initial pool of structures. This pool is supplemented with structures generated by AlphaFold2 using reduced-depth multiple sequence alignments (AF2-rMSA)^52^ to further promote conformational diversity. Although AlphaFold2 does not predict IDP ensembles, it can provide valuable insights into the structural propensities of conditionally folded disordered regions.^87^ Here, these predicted structures serve as additional starting points to seed conformational basins, such as those associated with transient helical states, whose equilibrium populations are subsequently inferred from MD simulations using the learned thermodynamic model. The framework is designed to be flexible, and candidate structures could in principle be drawn from any collection of preferred methods, such as IDPForge,^69^ Bioemu,^59^ Starling,^66^ or other approaches.

The second module, **Representative structure selection**, clusters this pool in a reduced structural feature space to select 10 representative conformations (see the “Representative Structure Selection” section in Methods). This number was chosen to retain structurally diverse starting points spanning the major regions of the initial ensemble (Supporting Fig. S1) while maintaining a computationally tractable number of independent simulations in the subsequent module.

The third module, named **Multi-temperature all-atom MD**, then initializes independent, short, unbiased all-atom MD simulations from each representative conformation at six different temperatures spanning a wide range. The training temperatures used for each benchmark system are listed in Supporting Table S2. This strategy is conceptually similar to traditional replica-exchange methods ^88,89^ in that it takes advantage of sampling at multiple temperatures to enhance conformational coverage, but differs in two key respects: simulations at different temperatures do not need to communicate with one another as they run, and IDPAnneal uses a small number of widely spaced temperatures rather than the dense, closely overlapping temperature ladder typical of replica exchange. Because the thermodynamics learning stage described below occurs separately, after all MD has been performed, this post-processing design means additional rounds of MD can always be run later and incorporated to further improve sampling if needed.

The fourth module, **Training and learning thermodynamics**, comprises three components and forms the core of IDPAnneal. By combining generative AI with thermodynamics and statistical mechanics, this module learns the underlying physics of temperature dependence from a limited set of short, individually unconverged simulations at discrete temperatures, enabling the subsequent rapid prediction of Boltzmann-weighted conformational ensembles at arbitrary temperatures. First, feature selection identifies a compact set of informative collective variables from the pooled multi-temperature trajectories using Automatic Mutual Information Noise Omission (AMINO)^85^ (see the “Feature selection” section in Methods). SPIB^76^ then operates in this feature space to learn a two-dimensional latent representation and associated metastable-state labels, retaining the slow, dynamically relevant features of the system (see the “SPIB” section in Methods). Finally, the Thermodynamic Maps (TM) model, ^73,77^ a score-based generative model, is trained directly in this low-dimensional latent space to learn a continuous thermodynamic representation from sparse simulation data that extends beyond the temperatures explicitly sampled by MD (see the “Thermodynamic Maps” section in Methods).

Finally, in the fifth module, named **Atomistic ensemble generation at any temperature**, the trained TM model is used to generate conformational ensembles. At any target temperature, TM generates samples from the learned latent-space distribution, which are then converted to atomistic conformations through nearest-neighbor backmapping. Each generated latent point is assigned to its closest frame in the training simulation data based on Euclidean distance in SPIB space, while a system-specific distance threshold excludes samples that lie too far from any reference configuration (see the “Atomistic ensemble generation at any temperature” section in Methods). Mapping the generated samples back to full atomic coordinates enables direct calculation of any structural or ensemble observable of interest.

Together, these five modules allow IDPAnneal to generate thermodynamically weighted atomistic ensembles across a continuous range of temperatures, including conditions not explicitly used during training. Additional details of each module are provided in the Methods section. To facilitate broader adoption and reproducibility, we have also integrated all five modules into a fully automated, end-to-end pipeline, available through our group GitHub repository (see Code Availability).

### Overview of the model systems

We selected four benchmark systems with a range of temperature-dependent behavior to test whether IDPAnneal can capture temperature-dependent ensembles while reproducing both global and local properties of IDPs (Supporting Table S1). To test the ability of IDPAnneal to generate ensembles with the right global attributes, the disordered fragment of cold-shock protein (CspM34, 34 residues) and the N-terminal domain of HIV integrase (IN, 57 residues) were selected primarily to test whether the model can reproduce sequence-dependent changes in chain dimensions.^80,90^ To test the ability of IDPAnneal to generate ensembles with the right local attributes, Ace-(AAQAA)_3_-NH_2_ (AAQAA_3_, 15 residues) and the C-terminal fragment of TDP43 (TDP43 CR, aa: 310–350, 41 residues) were selected primarily to test whether the model can recover temperature-dependent residual secondary structure propensities.^44,91,92^

The selected proteins span distinct sequence compositions and structural contexts. The first, CspM34, is a disordered segment derived from a globular cold-shock protein with an all-*β* fold. The second, IN, is disordered in the absence of Zn^2+^ but adopts an all-*α* structure upon Zn^2+^ binding. Previous smFRET and simulation studies showed that these proteins do not follow a simple universal response to temperature.^80,90^ Instead, their chain dimensions change in an exquisitely sequence-dependent manner, reflecting differences in hydrophobicity, net charge, and charge patterning.^90^

Finally, the third and fourth proteins, AAQAA_3_ and TDP43 CR, complement these systems by focusing on local residual structure. AAQAA_3_ is a canonical 15-residue helix–coil peptide whose temperature-dependent helix propensity has been measured by NMR.^91^ TDP43 CR extends this test to a longer and more heterogeneous disordered region from a neurodegeneration-associated RNA-binding protein. This segment contains a conserved transiently helical region spanning residues 320–341, as previously characterized by NMR and molecular simulations.^44,92^ Overall, these systems allow us to evaluate whether IDPAnneal can reproduce temperature-dependent ensemble behavior across both global and residue-level properties.

### IDPAnneal recovers temperature-dependent free-energy landscapes and state populations from limited MD sampling

We first asked whether IDPAnneal could recover temperature-dependent free-energy landscapes and state populations from limited MD sampling. To test this uniformly across systems of different sizes, we used the same 200 ns training window from each representative conformation for four IDPs spanning nearly a fourfold range in chain length, from the 15-residue AAQAA_3_ peptide to the 57-residue IN domain, without increasing the simulation length for larger systems. For each system, ten representative conformations were simulated at each of six temperatures, yielding 2 *µ*s of aggregate sampling per temperature and 12 *µ*s of training data per system. These same trajectories were then extended to provide about 60–83 *µ*s of total sampling per system as the validation reference.

For each system, IDPAnneal first learned a common SPIB representation from the short training trajectories. The TM component then generated temperature-dependent samples within this representation, while the extended validation trajectories were projected through the same trained SPIB model to assign latent coordinates and metastable states (see Methods for details). Thus, the training MD, IDPAnneal, and validation MD could be compared directly through their free-energy surfaces and state populations (Fig. 2A).

**Figure 2:**
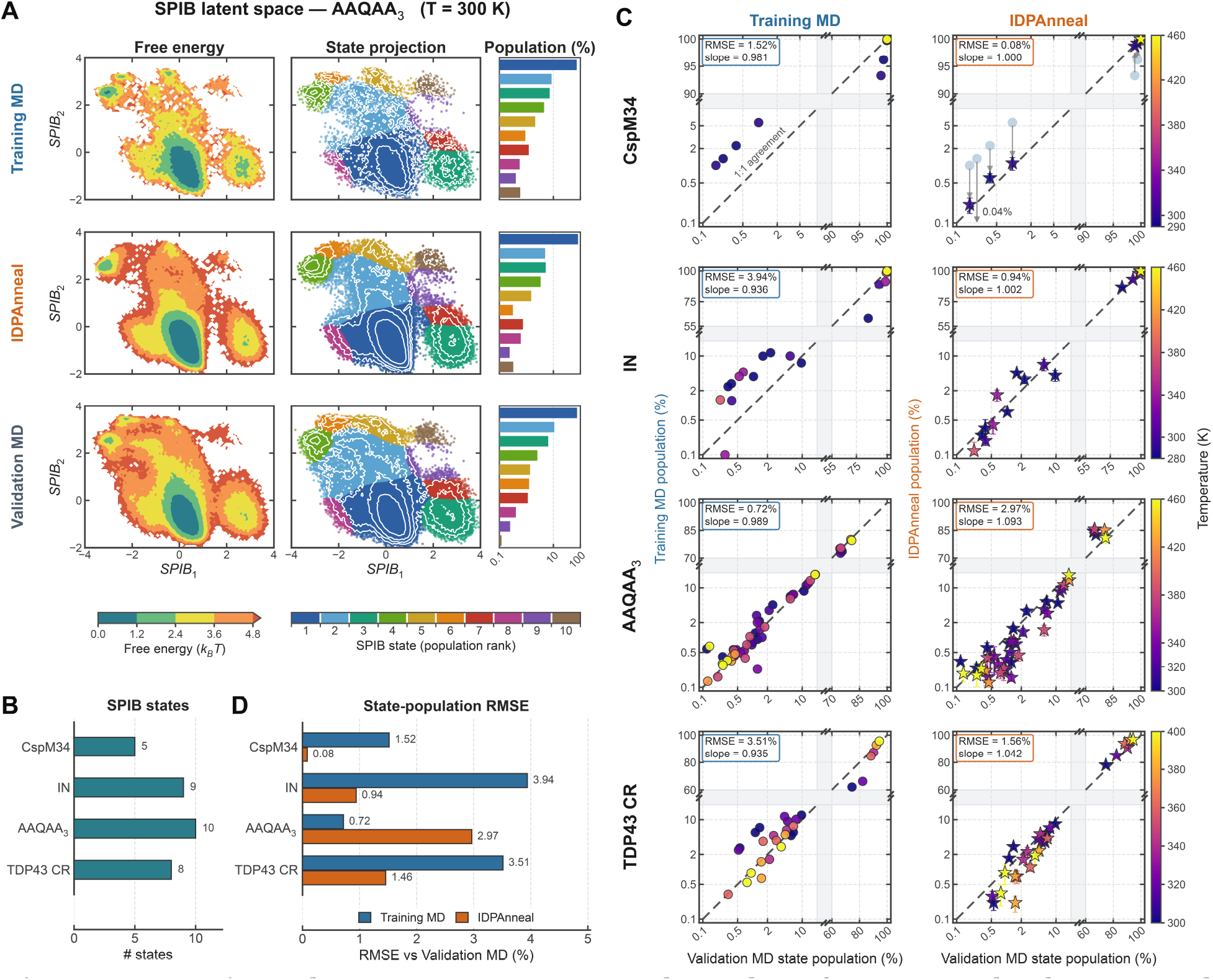
IDPAnneal recovers temperature-dependent free-energy landscapes and state populations from limited training MD. **(A)** Representative SPIB latent-space landscape for AAQAA_3_ at 300 K. Free-energy surfaces (left), metastable-state assignments (middle), and corresponding state populations (right) are shown for the training MD simulations (top), IDPAnneal prediction (middle), and longer validation MD simulations (bottom). IDPAnneal reproduces the organization of the latent landscape and the relative populations of the metastable states observed in validation MD. **(B)** Number of metastable states identified by SPIB module for each benchmark system: CspM34, IN, AAQAA_3_, and the TDP43 CR. **(C)** State populations obtained directly from the training MD simulations (left) or predicted by IDPAnneal (right), compared with populations from longer validation MD simulations across temperatures. Each point represents the population of a metastable state at a given temperature, with temperature indicated by color. The dashed line denotes perfect agreement (*y* = *x*); inset values report the population RMSE and slope relative to validation MD. Across the four systems, IDPAnneal improves agreement with the validation-MD state populations and captures their temperature-dependent redistribution. The rare-state regime (state populations *<* 0.1%) are shown separately in Supporting Fig. S6. **(D)** Summary of state-population RMSE relative to validation MD for the training MD simulations and IDPAnneal across all four benchmark systems.

We first examined recovery of the free-energy landscape. For AAQAA_3_ at 300 K, IDPAnneal reproduced the major basins observed in the validation MD, including their overall topology and relative free-energy organization (Fig. 2A, left). Corresponding landscapes across all six temperatures and for the other benchmark systems are shown in Supporting Figs. S2-S5. Across these comparisons, IDPAnneal captured the temperature-dependent redistribution of the landscape, with multiple distinct basins populated at lower temperatures and broader disordered regions becoming increasingly populated at higher temperatures, consistent with the extended MD trajectories.

We next quantified recovery of the temperature-dependent populations of individual metastable states. At the system-specific SPIB lag times used here, each benchmark was resolved into multiple metastable states, indicating substantial conformational heterogeneity at the corresponding dynamical resolution (Fig. 2B; Supporting Table S5). Specifically, the SPIB component of IDPAnneal identified 5 states for CspM34, 9 for IN, 10 for AAQAA_3_, and 8 for TDP-43 CR. For each state and temperature, we first compared the population estimated directly from the short training MD with that obtained after extended sampling (validation MD) (Fig. 2C, left), and then performed the same comparison using the populations predicted by IDPAnneal (Fig. 2C, right). Although the short trajectories already captured the major metastable states, their populations showed finite-sampling deviations from the validation MD simulations. For CspM34, IN, and TDP43 CR, IDPAnneal substantially tightened this agreement, shifting the predicted populations toward the line of perfect agreement across temperatures. We additionally examined the rare-state regime (state populations *<* 0.1%) (Supporting Fig. S6). At several temperatures, IDPAnneal assigned finite and correct populations to states that were not even observed within the corresponding short training trajectories, consistent with TM leveraging information about states sampled elsewhere in the multi-temperature training data. The rarest states showed the greatest variability across training MD, IDPAnneal, and validation MD, consistent with the larger sampling uncertainty expected for sparsely populated states, and occasionally exhibited zero–nonzero population mismatches.

State-population RMSE further summarized this trend (Fig. 2D), with IDPAnneal substantially improving agreement for CspM34, IN, and TDP43 CR. For AAQAA_3_, the shortest system in the benchmark set, the short training trajectories already reproduced the validation state populations closely, leaving little room for further correction of the learned temperature-dependent populations.

Together, these results show that relatively short multi-temperature simulations can capture the relevant metastable state space, while IDPAnneal learns the temperature-dependent statistical weights needed to recover the distributions observed after substantially longer MD sampling. Importantly, these additional learning steps add little computational overhead relative to extending the MD simulations. As quantified below in *IDPAnneal enables cost-effective temperature-dependent ensemble generation*, the dominant cost remains the short training MD, while the downstream model can be reused to generate ensembles efficiently across arbitrary target temperatures. This agreement at the level of both the latent free-energy landscape and individual metastable-state populations provides a state-resolved validation of the learned ensembles before assessing their structural properties below.

### IDPAnneal recovers temperature-dependent global dimensions and their distributions

Having established recovery of the underlying state-resolved free-energy landscapes, we next asked whether IDPAnneal reproduces global chain dimensions across temperatures. Here, we focused on the *R_g_* and its temperature-dependent distribution, *P* (*R_g_, T*), using the validation MD trajectories as our reference. For simplicity, we refer to *P* (*R_g_, T*) distributions as *P* (*R_g_*) and additionally specify the pertinent temperature. We first projected *R_g_* onto the SPIB latent spaces to examine how global dimensions are organized within the learned landscapes (Supporting Fig. S7). Compact and expanded conformations occupied distinct regions of SPIB space, showing that the learned representation successfully resolves sub-ensembles with different global dimensions.

We then examined how these global dimensions change with temperature by backmapping IDPAnneal-generated latent samples to atomistic MD configurations and computing *R_g_* for the resulting ensembles. Across all four benchmark systems, IDPAnneal closely reproduced the temperature dependence of mean *R_g_* observed in the validation MD (Fig. 3A). This included pronounced temperature-dependent compaction for CspM34 and AAQAA_3_, the non-monotonic response of IN, and the comparatively weak temperature dependence of TDP43 CR. Across all systems and training temperatures, the IDPAnneal mean *R_g_* values closely tracked the validation reference (Fig. 3B), agreeing more closely with validation MD than the training MD ensembles themselves: RMSE decreased from 0.034 to 0.025 nm, while the maximum deviation decreased from 0.129 to 0.085 nm (Supporting Fig. S8).

**Figure 3:**
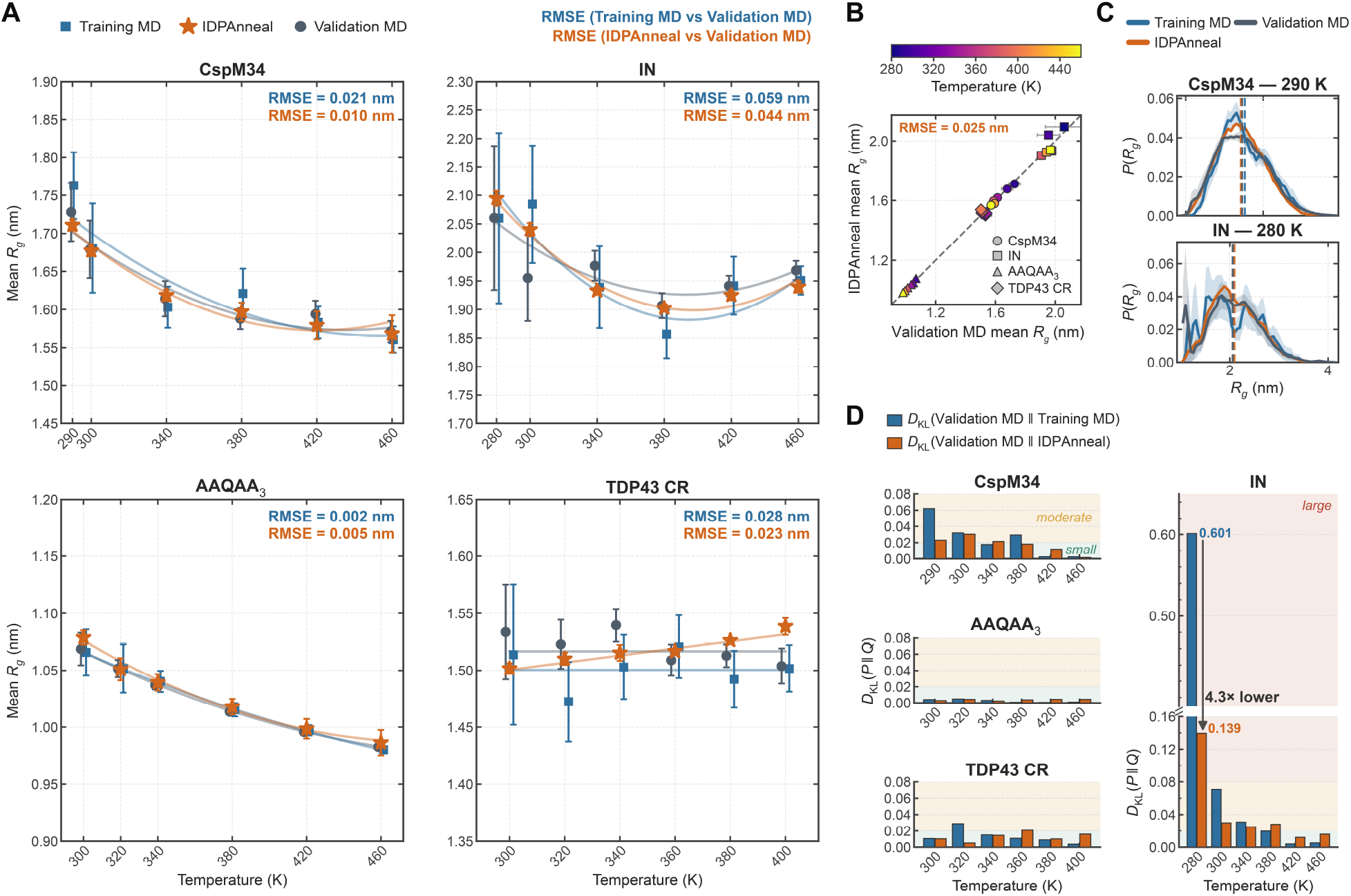
IDPAnneal recovers temperature-dependent global dimensions measured by radius of gyration and its distributions. **(A)** Mean radius of gyration (*R_g_*) as a function of temperature for CspM34, IN, AAQAA_3_, and TDP43 CR, comparing training MD (blue squares), IDPAnneal (orange stars), and validation MD (slate circles). Error bars denote ±1 SEM across independent trajectories for training and validation MD and across three seeds for IDPAnneal. Faint curves are polynomial fits shown as guides to the eye, with the polynomial degree (0–2) selected by Bayesian Information Criterion (BIC) using the validation MD data. For TDP43 CR, constant guides were used for the MD datasets, whereas a linear guide was used for IDPAnneal to highlight its slight increase in *R_g_* with temperature. RMSE values quantify agreement with validation MD across temperatures. **(B)** IDPAnneal mean *R_g_* versus validation-MD mean *R_g_* across all systems and temperatures. Marker shape denotes the benchmark system and color denotes temperature; the dashed line indicates perfect agreement (*y* = *x*). Error bars denote ±1 SEM, calculated as in panel A. The RMSE across all systems and temperatures is 0.025 nm. **(C)** Representative *R_g_* probability distributions, *P* (*R_g_*), for CspM34 at 290 K and IN at 280 K, comparing training MD (blue), IDPAnneal (orange), and validation MD (slate). Shaded bands denote ±1 SEM, calculated bin-by-bin across the same independent trajectories used in panel A for training and validation MD and across three seeds for IDPAnneal. Dashed vertical lines indicate the corresponding mean *R_g_* values. **(D)** Kullback–Leibler divergence, *D*_KL_(*P* ||*Q*), between the validation-MD distribution (*P*) and the training-MD or IDPAnneal distribution (*Q*) at each temperature. Blue and orange bars correspond to *D*_KL_(Validation MD∥Training MD) and *D*_KL_(Validation MD∥IDPAnneal), respectively. Background shading indicates small, intermediate, and large divergence regimes. The IN panel uses a broken *y*-axis to display the larger divergence at 280 K together with the smaller values at the remaining temperatures; at 280 K, IDPAnneal reduces *D*_KL_ from 0.601 to 0.139, a 4.3-fold reduction.

IDPAnneal’s ability to capture these distinct temperature-dependent changes in chain dimensions was made possible by learning from explicit-solvent all-atom simulations, which account for the competing contributions of intrachain interactions, protein hydration, and conformational entropy /citezerze2015sequence. While these effects arise naturally in explicit-solvent all-atom MD, implicit-solvent and coarse-grained models generally require explicit parameterization of temperature-dependent effective interactions to capture such behavior.^46,47^ Therefore, IDPAnneal takes advantage of the atomistic resolution and explicit treatment of solvent to learn these non-trivial temperature dependent ensemble responses while substantially reducing the sampling cost.

Furthermore, the same temperature-dependent behavior was retained at temperatures not explicitly used for training. At these completely unseen intermediate temperatures, IDPAnneal produced smooth changes in mean *R_g_* that followed the trends defined by the training temperatures (Supporting Fig. S9). Thus, the learned temperature dependence is not restricted to the discrete conditions used to train TM, but extends continuously between them.

Agreement in mean *R_g_*, however, does not necessarily imply recovery of the underlying conformational heterogeneity, which can be notoriously non-trivial for IDPs.^4,93^ We therefore compared the full *P* (*R_g_*) distributions from training MD, IDPAnneal, and validation MD. Representative examples for CspM34 at 290 K and IN at 280 K show that IDPAnneal shifts the *P* (*R_g_*) distributions obtained from limited training MD toward those observed after extended sampling (Fig. 3C), with corresponding distributions for all systems and temperatures shown in Supporting Figs. S10-S13. We quantified this distribution-level agreement across the full benchmark set using the Kullback–Leibler divergence, *D*_KL_(*P* ||*Q*),, where *P* is the validation-MD distribution and *Q* is either the training-MD or IDPAnneal distribution (Fig. 3D).

Not surprisingly, at higher temperatures, the *R_g_* distributions were generally already close to the validation reference, resulting in small divergences for both training MD and IDPAnneal. Larger finite-sampling deviations were more apparent at lower temperatures, where IDPAnneal reduced the divergence for conditions including CspM34 at 290 K and TDP43 CR at 320 K. The most pronounced correction occurred for IN at 280 K, where the short training trajectories produced a markedly different *R_g_* distribution; IDPAnneal reduced *D*_KL_ from 0.601 to 0.139, a 4.3-fold decrease.

Together, these results show that IDPAnneal recovers both the temperature dependence of mean chain dimensions and the conformational distributions underlying those averages. The largest improvements occur under conditions where limited MD sampling leaves appreciable distributional bias, whereas differences are smaller when the short-trajectory distributions already agree closely with extended validation MD. Within the accuracy of the underlying force field, IDPAnneal therefore reproduces global ensemble properties that otherwise emerge only after substantially longer MD sampling.

### IDPAnneal resolves temperature-dependent transient secondary structure and its coupling to global dimensions

Having established that IDPAnneal recovers global chain dimensions, we next asked whether the learned ensembles also preserve temperature-dependent local properties such as transient secondary structure. We focused on AAQAA_3_ and TDP-43 CR for this analysis. For TDP-43 CR, we quantified helicity over residues 320–335, which have been shown by NMR to form a transient *α*-helical structure.^92^ Mapping the mean *α*-helix fraction onto the IDPAnneal latent landscapes at 300 K revealed regions with markedly different secondary-structure content (Fig. 4A). In both systems, highly helical conformations were concentrated in specific regions of SPIB space and separated from more disordered conformational basins. Thus, IDPAnneal resolves regions of the conformational space with distinct local structural features.

**Figure 4:**
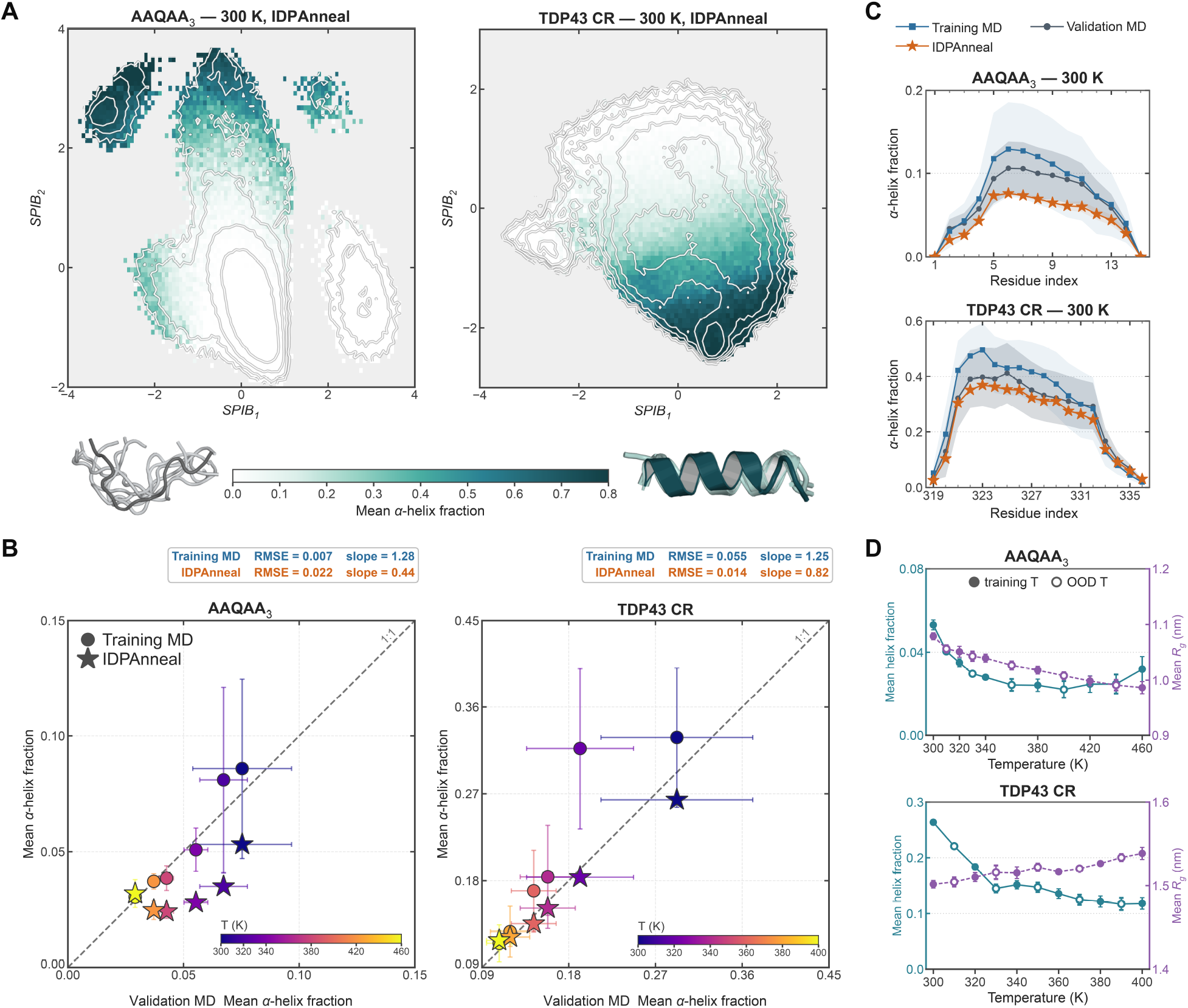
IDPAnneal recovers temperature-dependent transient helicity at residue and ensemble levels. We examined AAQAA_3_, a model helix–coil system,^91^ and TDP43 CR, focusing on residues 320–335, a region reported to exhibit transient helicity at the single-chain level.^92^ **(A)** IDPAnneal SPIB latent spaces at 300 K for AAQAA_3_ and TDP43 CR, colored by the mean *α*-helix fraction of configurations sampled in each region, with free-energy contours overlaid. Cartoon structures are shown solely as visual guides to the helix-fraction colormap. **(B)** Mean *α*-helix fraction predicted by training MD (circles) and IDPAnneal (stars) versus validation MD across temperatures. For TDP43 CR, the mean helix fraction is calculated over residues 320–335. Point color denotes temperature and the dashed line indicates perfect agreement (*y* = *x*). Error bars denote ±1 SEM on both axes: across independent MD trajectories for training and validation MD, and across three independently trained seeds for IDPAnneal. Annotations report RMSE and slope relative to validation MD. **(C)** Residue-resolved *α*-helix fractions at 300 K for AAQAA_3_ and TDP43 CR, comparing training MD (blue squares), IDPAnneal (orange stars), and validation MD (slate circles). Shaded bands denote ±1 SEM across independent MD trajectories for training and validation MD and across three independently trained seeds for IDPAnneal. **(D)** Temperature dependence of the IDPAnneal-predicted mean *α*-helix fraction (teal, left axis) and mean radius of gyration (*R_g_*; purple, right axis) for AAQAA_3_ and TDP43 CR. Filled markers denote temperatures included in training and open markers denote out-of-distribution temperatures.

We next examined whether IDPAnneal recovered the populations of these transiently structured conformations across temperatures. For TDP43 CR, IDPAnneal substantially improved agreement with the validation MD relative to the short training trajectories, reducing the RMSE in mean *α*-helix fraction from 0.055 to 0.014 (Fig. 4B). For AAQAA_3_, the short training trajectories already reproduced the validation-MD helix fractions closely, whereas IDPAnneal modestly underestimated helicity at lower temperatures while preserving its progressive decrease with increasing temperature. This mirrors the slightly lower state-population accuracy of IDPAnneal for AAQAA_3_ (Fig. 2), suggesting that small weighting errors in low-population helical states can noticeably affect mean helicity while global *R_g_* and *P* (*R_g_*) remain accurately reproduced (Fig. 3).

We next examined whether these ensemble-level trends were preserved at residue resolution. At 300 K, IDPAnneal reproduced the residue-level *α*-helical profiles of both systems (Fig. 4C): helicity in AAQAA_3_ remained concentrated in the central residues, while TDP43 CR retained the partially helical character of its transiently structured region seen in the validation MD. Thus, IDPAnneal preserves both the extent and sequence localization of transient secondary structure. Finally, we examined how local helicity and global dimensions evolve together across temperatures, including temperatures not explicitly used for training (Fig. 4D). In both systems, IDPAnneal predicted a smooth decrease in helicity with increasing temperature. The corresponding global responses, however, were distinct: AAQAA_3_ became progressively more compact as helicity decreased, whereas TDP43 CR lost substantial helicity while its mean *R_g_* changed only modestly. These contrasting responses show that temperature-driven loss of local structure does not map uniquely onto global chain expansion or compaction. Rather, IDPAnneal resolves both levels of the ensemble simultaneously, capturing temperature-dependent changes in transient secondary structure together with their system-specific relationship to global dimensions.

### IDPAnneal resolves state-level mechanisms underlying temperature-dependent ensemble changes

While ensemble-averaged observables provide a useful description of the temperature-dependent behavior of IDPs, they offer only a partial view of the underlying conformational landscape. In particular, they do not reveal which conformational states are stabilized or destabilized upon changing temperature, what structural features distinguish these states, or how each state contributes to the overall ensemble response. Even a weak temperature dependence of an ensemble-averaged observable may mask substantial changes in the underlying conformational populations. We therefore used the state-resolved representation of IDPAnneal to decompose temperature-dependent behavior into changes in metastable-state populations and differences in the structural properties of the states themselves. We illustrate this analysis for IN and TDP-43 CR, which show contrasting ensemble-level responses: IN exhibits a pronounced non-monotonic change in global chain dimensions with temperature (Fig. 3A; Supporting Fig. S9), whereas TDP-43 CR shows only weak temperature dependence in global dimensions despite substantial temperature-dependent changes in local structure (Fig. 3A; Fig. 4D, bottom).

For both systems, IDPAnneal also provides atomistic structures of the metastable states (Fig. 5A,D), with their state-resolved structural properties summarized in Supporting Tables S8–S9. Their temperature-dependent populations are shown in Fig. 5B,E, and the contributions of individual states to the ensemble-averaged *R_g_* and *α*-helix fraction are illustrated at representative temperatures in Fig. 5C,F. Together, these complementary views enable direct interpretation of the microscopic origins of the observed global and local structural changes.

**Figure 5:**
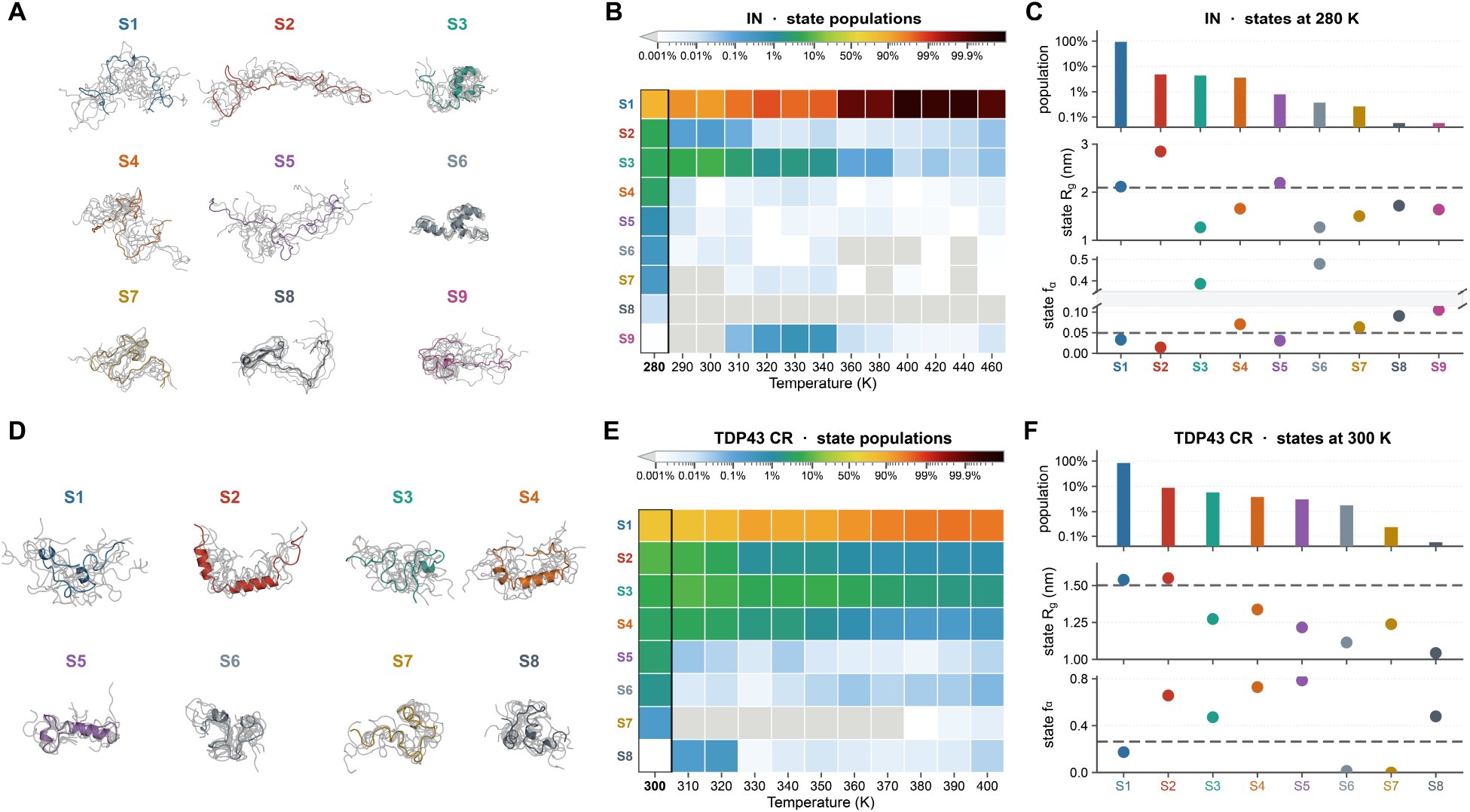
IDPAnneal resolves temperature-dependent ensemble changes into metastable-state populations and state-specific structural properties. (A,D) Representative atomistic structures of the SPIB metastable states for IN (**A**) and TDP-43 CR (**D**). For each state, 20 conformations are randomly selected and superposed to illustrate within-state structural heterogeneity, with one conformation highlighted in the corresponding state color. Quantitative structural properties of the states are provided in Supporting Tables S8 and S9. States are ordered by population at the lowest temperature. **(B,E)** Temperature-dependent populations of the SPIB metastable states for IN (**B**) and TDP-43 CR (**E**). Color indicates state population on a logit scale, spanning rare to dominant states; blank cells indicate populations below 0.001%. The outlined column marks the temperature examined in panels **C** and **F**. **(C,F)** State-resolved decomposition of the ensembles at 280 K for IN (**C**) and 300 K for TDP-43 CR (**F**). Bars show state populations on a logarithmic scale, while markers show the corresponding state-specific *R_g_* and *f_α_*. Dashed horizontal lines denote the ensemble-averaged values at the same temperature.

IN displays a pronounced non-monotonic change in chain dimensions, with mean *R_g_* decreasing from approximately 2.10 nm at low temperature to a minimum near 1.89 nm at intermediate temperature before increasing again at higher temperature. State-resolved analysis shows that this behavior arises from redistribution among a small number of metastable states with distinct global dimensions and secondary-structure content (Fig. 5A–C; Supporting Table S8). At 280 K, the ensemble is dominated by S1 (*R_g_* = 1.98 nm; 86.7%), but also contains the substantially more expanded S2 state (*R_g_* = 2.80 nm; 4.51%) and the compact, partially helical S3 state (*R_g_* = 1.34 nm; *f_α_* = 0.30; 4.09%) (Fig. 5C). As temperature initially increases, the population of S3 rises to 6.74% near 300 K while the contribution from the expanded S2 state decreases, shifting the ensemble toward smaller *R_g_*. At intermediate temperatures, S9 (*R_g_* = 1.53 nm) also becomes selectively populated, further favoring compact conformations. At higher temperatures, these compact minor states are depleted and the ensemble becomes increasingly dominated by S1, whose population exceeds 99% above 360 K. Thus, the non-monotonic temperature dependence of the ensemble-averaged *R_g_* reflects the changing balance among an expanded minor state, compact and partially helical minor states, and the dominant S1 basin.

TDP-43 CR shows the opposite behavior: mean *R_g_* changes only modestly with temperature, whereas the *α*-helix fraction over residues 320–335 decreases strongly (Fig. 4D, bottom). At 300 K, the ensemble is considerably heterogeneous: the relatively disordered S1 state accounts for 78.1% of the population, while several helix-rich states remain substantially populated, including S2 (8.19%; *f_α_* = 0.62), S3 (5.39%; *f_α_* = 0.47), S4 (3.56%; *f_α_* = 0.68), and S5 (2.85%; *f_α_* = 0.78) (Fig. 5D–F; Supporting Table S9). With increasing temperature, these helix-rich states are progressively depleted as population shifts toward the more weakly helical S1 basin: S1 rises to 92.3% by 330 K and 96.8% by 400 K, while S2–S5 collectively become minor components of the ensemble. The temperature-dependent loss of helicity therefore arises largely from redistribution away from helix-rich metastable states toward the weakly helical dominant basin. In contrast to IN, these substantial local structural changes occur with only a small change in global chain dimensions.

Together, these examples show that ensemble-averaged observables alone can obscure the distinct microscopic mechanisms underlying temperature-dependent structural responses. By resolving both metastable-state populations and their structural properties, IDPAnneal connects ensemble-level behavior to the underlying redistribution among structurally distinct conformational states.

### IDPAnneal enables cost-effective temperature-dependent ensemble generation

Beyond recovering temperature-dependent ensembles and their underlying state-level mechanisms, IDPAnneal substantially reduces the computational cost required to obtain these ensembles relative to extended validation MD. For IN, the longest IDP benchmarked here at 57 residues, the complete IDPAnneal workflow, including 200 ns of training MD from each of 10 initial conformations at six temperatures, required approximately 612 GPU-h (V100-SXM2-32GB), compared with approximately 4164 GPU-h for 82.5 *µ*s of aggregate validation MD over the same 10 conformations and six temperatures, with all MD simulations performed on NVIDIA Tesla V100 GPUs (V100-SXM2-32GB), corresponding to a ∼6.8-fold reduction in total computational cost (Supporting Table S10). The dominant computational bottleneck in IDPAnneal is the generation of the short multi-temperature training MD data. Once this common 200 ns sampling is excluded from both approaches, the computational advantage of the learned model becomes substantially larger. Extending the same trajectories beyond the initial 200 ns requires approximately 3559 GPU-h, whereas the downstream IDPAnneal workflow—including AMINO feature selection, SPIB training, TM training, and ensemble generation—requires only approximately 7.1 GPU-h. This corresponds to an approximately 504-fold reduction in additional computational cost after the initial training data have been generated. The generation stage itself is also comparatively inexpensive. TM produced 100,000 samples per temperature in approximately 50 min, allowing large temperature-resolved ensembles to be generated efficiently across both training and additional target temperatures. The key computational advantage therefore arises from separating conformational exploration from thermodynamic weighting: short multi-temperature simulations provide access to the relevant states, while IDPAnneal learns their temperature-dependent statistical weights that would otherwise require substantially longer simulations to converge.

## Conclusions

In this work, we introduced IDPAnneal, a physics-guided generative AI framework that learns temperature-dependent, state-resolved atomistic ensembles of IDPs from limited multi-temperature MD sampling. Across four benchmark systems spanning nearly a fourfold range in chain length and distinct temperature responses, IDPAnneal recovered the free-energy landscapes and metastable-state populations observed after substantially longer MD sampling, while reproducing global chain dimensions, full *P* (*R_g_*) distributions, and residue-resolved transient secondary structure. Importantly, the learned temperature dependence was not restricted to the discrete conditions used for training: IDPAnneal generated smoothly varying ensembles at intermediate temperatures that were never explicitly simulated. Thus, rather than requiring long independent simulations at every condition, IDPAnneal uses limited atomistic sampling together with statistical-physics-based thermodynamic learning to reconstruct a continuous, temperature-resolved ensemble at substantially lower computational cost.

It is worth emphasizing that the choice of initial seeds used to launch the training MD is also an important factor in achieving adequate conformational coverage. IDPAnneal can learn and correct the temperature-dependent statistical weights of states represented in the training data, but it cannot recover states that are never sampled. The diversity and number of starting conformations are therefore important, and longer or more heterogeneous IDPs may require additional seeds or iterative rounds of sampling. Because the framework is modular and post-processing based, such additional conformations and simulation data can be incorporated as needed.

The present study validates IDPAnneal primarily against substantially longer simulations generated with the same underlying force field. The results therefore demonstrate that IDPAnneal can reproduce key properties of the *force-field-defined* ensemble observed in extended MD, rather than absolute experimental accuracy, an important distinction given that even state-of-the-art IDP force fields can retain systematic discrepancies with experiment.^29^ At the same time, the post-processing nature of IDPAnneal provides a natural route for incorporating experimental constraints. Bayesian and maximum-entropy approaches offer a rigorous framework for refining simulation-derived ensembles against measured observables while minimally perturbing the prior ensemble, ^94^ and recent work has shown that combining extensive NMR and SAXS measurements with atomistic simulations can yield highly accurate, and in favorable cases substantially less force-field-dependent, IDP ensembles.^29^ More broadly, integrating NMR, SAXS, smFRET, and related observables could further refine the learned thermodynamic landscapes by constraining state populations and structural features to improve agreement with experiment.

A key feature of IDPAnneal is its state-resolved representation of heterogeneous IDP conformational landscapes, allowing both metastable-state populations and their atomistic structural properties to be analyzed. This view reveals microscopic mechanisms that are obscured by ensemble-averaged observables alone. For IN, the non-monotonic change in global dimensions arises from temperature-dependent redistribution among expanded, compact, and partially helical metastable states. TDP-43 CR shows a distinct response: its global dimensions vary only weakly with temperature, whereas the substantial loss of transient helicity arises largely from depletion of helix-rich states in favor of the more disordered dominant basin.

TDP-43 CR also illustrates the potential value of such state-resolved atomistic ensemble models for experimentally challenging IDPs implicated in neurodegenerative disease. NMR has identified a conserved transiently helical segment within this region,^92^ yet its conformational heterogeneity, transient interactions, and strong aggregation propensity complicate detailed structural characterization.^45,92^ By resolving distinct metastable states together with their atomistic structures and populations, IDPAnneal provides structural hypotheses for metastable states that are difficult to characterize directly by experiment and could help connect ensemble-averaged measurements to their underlying conformational states. Temperature is not only a thermodynamic control variable but also a physiological signal cells respond to thermal stress in part through temperature-sensitive IDRs that undergo condensation as an adaptive response,^95^ and TDP-43 is recruited to stress granules under heat stress.^96,97^ State-resolved, temperature-dependent ensembles could therefore help connect how thermal perturbations reshape individual conformational states to how cells sense and respond to stress, and to how such responses go awry in disease.

Environment-resolved ensembles also open new avenues for diagnosis and therapy. Conventional structure-based drug discovery is difficult for IDPs because they lack persistent binding pockets, yet small molecules can selectively engage and reshape heterogeneous IDP ensembles,^98,99^ often by shifting the relative populations of pre-existing conformational states rather than stabilizing a single structure. Because IDPAnneal generates thermodynamically weighted atomistic structures together with their state populations, it is suited to identifying ligand-accessible states, performing ensemble docking, ^100^ and evaluating ligands that selectively deplete disease-associated states. Likewise, if specific proteoforms or environmental conditions associated with disease shift IDPs toward characteristic conformational states, these states and their associated structural signatures could serve as mechanistically grounded biomarkers.

While this work focuses on temperature-dependent conformational ensemble generation, our broader goal is to learn IDP ensembles jointly as functions of sequence and environment. Future work will extend IDPAnneal with exponentially tilted Thermodynamic Maps (expTM),^77^ which generalizes thermodynamic learning to multiple control variables and has successfully demonstrated sampling across pressure and chemical potential. Future implementations could incorporate variables such as pH, ionic strength, solvent composition, ligand or cosolute concentration, and molecular crowding, together with discrete chemical perturbations such as post-translational modifications.

Ultimately, biologically realistic IDP behavior will require learning these variables jointly because multiple environmental factors act simultaneously and can reshape the same conformational landscape in coupled ways. Coupled with experimental constraints, such extensions would move toward a general framework in which sequence and environmental context specify a thermodynamically consistent, atomistic conformational ensemble. In this form, IDPAnneal could provide both an efficient predictive tool and a mechanistic bridge from sequence and environment to molecular structure, function, and ultimately therapeutic modulation.

## Acknowledgments

This research was funded, in part, by the Advanced Research Projects Agency for Health (ARPA-H) under Award Number AY2AX000277. The views and conclusions contained in this document are those of the authors and should not be interpreted as representing the official policies, either expressed or implied, of the U.S. Government. We thank UMD HPC’s Zaratan, IHC’s Beacon and NSF ACCESS (project CHE250038P) for computational resources. P.T. is an investigator at the University of Maryland-Institute for Health Computing, which is supported by funding from Montgomery County, Maryland, and the University of Maryland Strategic Partnership: MPowering the State, a formal collaboration between the University of Maryland, College Park, and the University of Maryland, Baltimore. We thank Dr. Yunrui Qui and Dr. Lukas Herron for useful discussions.

## Methods

### Initial conformation pool

For each IDP system, we first generated a diverse pool of candidate conformations to serve as initial structures for all-atom MD simulations across different temperatures. These initial structures were drawn from two complementary sources.

The first source consisted of CGMD simulations performed using CALVADOS2^81^ or HPS-SS,^82^ two one-bead-per-residue coarse-grained force fields for IDPs. While CALVADOS2 accurately reproduces global conformational properties, HPS-SS additionally incorporates sequence-specific secondary-structure interactions to better capture transient helicity. For each system, a CGMD simulation was conducted at 300 K, with simulation details provided in the Supporting Information (SI). Structures sampled from the resulting trajectory were then backmapped to all-atom resolution using CG2All,^86^ yielding all-atom candidate structures. This component provides an efficient route for generating diverse IDP conformations that serve as starting points for downstream physics-based sampling.

The second source comprised structures generated by AlphaFold2 (AF2) with reduced multiple sequence alignment (rMSA) depth. ^52^ Although AF2 is not specifically designed for IDPs, reducing the MSA depth can promote conformational diversity while still capturing sequence regions with residual secondary-structure propensity. ^87^ For most benchmark systems, 320 structures were generated using an rMSA depth of 8:16. However, neither this number nor the selected rMSA depth is an intrinsic requirement of the framework. Additional rMSA settings, including 4:8, 2:4, and 1:2, can be used to further diversify the initial conformational library. For TDP43 CR, whose transient helical propensity is well established, we generated 320 structures at each of the 8:16, 4:8, 2:4, and 1:2 rMSA settings, yielding 1,280 AF2-derived structures.

For most benchmark systems, the initial pool therefore contained 1,320 all-atom structures: 1,000 obtained from CALVADOS2 coarse-grained molecular dynamics followed by CG2All backmapping,^86^ and 320 generated using AF2-rMSA sampling. For TDP43 CR, the initial library contained 2,000 structures backmapped from HPS-SS simulations and 1,280 structures generated using AF2-rMSA sampling, resulting in a total of 3,280 candidate conformations. Importantly, neither the number of structures nor the specific generation protocols is intrinsic to the framework. Candidate conformations can be obtained from any preferred approaches and serve only as an initial conformational library for subsequent physics-based refinement and sampling.

### Representative Structure Selection

To select representative starting structures (cluster centers) for all-atom MD, we clustered the initial pool of candidate conformations in a reduced structural feature space. For each structure, we computed all pairwise C*β*–C*β* distances, using C*α* atoms for glycine residues. These distances were ranked by their coefficient of variation across the full conformational pool, defined as the variance divided by the mean. Distances with a high coefficient of variation correspond to structural features that differ substantially among candidate conformations and therefore capture the dominant heterogeneity of the pool.

The highest-ranked pairwise distance features were retained and augmented with global IDP descriptors, including *R_g_*, *R_e_*_2_*_e_*, and asphericity. K-means clustering with (K = 10) was then performed in this feature space, and ten cluster centers were selected as initial structures for all-atom MD simulations. Depending on the available computational resources, a larger number of cluster centers may also be selected. This feature selection and clustering procedure identifies a compact set of representative conformations that captures the major structural variations in the initial ensemble, including differences in chain compaction and transient secondary structure. (Supporting Figure S1).

### Multi-temperature all-atom MD

Starting from the selected cluster centers, we performed explicit-solvent all-atom MD simulations to generate temperature-dependent reference ensembles for each IDP system. We used the Amber ff03ws protein force field,^30^ including its recently optimized variant (ff03w-sc)^33^ where appropriate, together with the TIP4P/2005 water model.^101^ This force-field family was selected because it has been developed and benchmarked for IDPs and has shown good performance in reproducing both global dimensions and local structural features of diverse IDP systems.^33,102^ Details of system preparation, solvation, equilibration, and production simulation parameters are provided in the SI (Supporting Table S2).

For each system, all-atom simulations were initiated from the ten representative cluster-center structures selected in the preceding module. From each starting structure, we performed 200 ns of unbiased simulation at each of six temperatures, yielding 2 *µ*s of aggregate sampling per temperature and 12 *µ*s of total sampling per system for model construction (Supporting Table S2). The six temperatures were selected to cover a broad range of conformational behavior, guided by previous studies of the IDP systems examined here, ^33,80,90^ and were spaced sufficiently apart to sample distinct conformational regimes rather than closely overlapping regions of conformational space.

For validation purposes, each trajectory was extended beyond the 200 ns training window, providing approximately 60–83 *µ*s of aggregate validation sampling per system (Supporting Table S3).These extended, unbiased trajectories served as reference data for evaluating the accuracy of the IDPAnneal-generated ensembles.

To further accelerate the computationally dominant all-atom MD stage, we have integrated NVIDIA’s cuPotential into the IDPAnneal workflow as an alternative to standard OpenMM. Preliminary benchmarks demonstrate an approximately twofold increase in simulation throughput. This acceleration is available in the current implementation but was not used to generate the simulation data reported in this study.

### Training and learning Thermodynamics

#### Feature selection

To construct collective variables (CVs) for training the SPIB model in next step, we pooled trajectories generated at all simulated temperatures and computed all pairwise C*α*–C*α* distances as initial candidate CVs. This choice provides a general representation of both local and long-range structural variation without requiring system-specific assumptions. However, for longer IDPs, the number of pairwise distances can reach several hundred, rendering subsequent analysis computationally expensive and difficult to interpret.

To obtain a compact and informative CV set, we used a two-step reduction procedure. First, we retained the pairwise distances with the largest coefficient of variation, following the same ranking criterion used in the representative structure selection module. This step removed distances that showed little variation across the pooled trajectories.

We then applied Automatic Mutual Information Noise Omission (AMINO) to eliminate the remaining redundant CVs.^85^ AMINO estimates the mutual information between candidate CVs in the given MD time series and identifies variables that carry overlapping conformational information. This step reduced the number of candidate CVs from several hundred to approximately 100 or fewer, yielding a tractable and interpretable feature set while preserving the dominant conformational information contained in the trajectories (Supporting Table S4 and Supporting Fig. S14).

Here we intentionally used pairwise C*α* distances as a simple, general representation applicable across all benchmark systems. Because the IDPAnneal workflow is modular, more expressive geometric descriptors could also be incorporated. For instance, multiscale writhe has recently been shown to resolve slow IDP motions and metastable states more effectively than conventional distance-based representations.^103^

#### State predictive information bottleneck (SPIB) module

The selected CV time series were used as input to the SPIB module^76^ to learn discrete state labels and low-dimensional latent representations. SPIB embeds the high-dimensional CV space into a lower-dimensional latent representation while minimizing the mutual information between the input and the latent representation, whereas the decoder predicts the state labels at a later time *t* + Δ*t* by maximizing the mutual information between the latent representation and future state labels. While balancing these mutual information terms, SPIB learns reaction coordinates (RC) that capture the slow degrees of freedom of the system and predicts the metastable states on the fly.

SPIB has one main hyperparameter in this context: the time lag Δ*t*. The time lag defines the dynamical timescale over which future states are predicted. For all systems, initial state labels were generated by applying principal component analysis (PCA) to the combined multi-temperature CV trajectories, retaining 50 principal components, followed by k-means clustering with K = 100. SPIB was then trained using a linear encoder, a nonlinear decoder, and a system-specific lag time.

We used a two-dimensional latent space to facilitate interpretation and visualization of the learned conformational landscape. Additional details on training hyperparameters are provided in the Supporting Table S5.

#### Thermodynamic Maps (TM) module

The two-dimensional SPIB latent representations were used as input for training the TM module to learn the temperature dependence of the IDP conformational ensemble. A TM is a score-based diffusion model that captures the complex data distribution across thermodynamic conditions and generates new samples at desired thermodynamic conditions. ^73,77,104^ The core idea of a score-based diffusion model is to learn the underlying data distribution and transform a simple noise distribution into samples that follow the data distribution through a learned reverse diffusion process.^105–108^ TM builds on this framework by conditioning the model on temperature and learning underlying data distributions across changing temperatures. The key advantage over conventional score-based diffusion models is that it enables extrapolation of the feature space at unseen temperatures. In this module of TM, the temperature controls the fluctuations, or variance, of the prior distribution.^73,104^ TM can be further expanded to expTM, in which additional thermodynamic variables such as pressure or chemical potential are incorporated through exponential tilting of the prior distribution.^77^ In this work, we primarily focused on a temperature-dependent ensemble prediction model. SPIB projections from simulations at all six temperatures were combined and used to train a temperature-based generative model TM in the two-dimensional latent space. The model therefore learns how the probability distribution over SPIB coordinates changes with temperature.

Additional details of TM initialization, temperature scaling, and training hyperparameters are provided in the SI (Supporting Table S6).

### Atomistic ensemble generation at any temperature

Once trained, the TM was used to generate new latent-space samples at target temperatures, including temperatures not used during model training. To reconstruct atomistic conformations from the generated SPIB coordinates, we applied a nearest-neighbor backmapping procedure. For each generated latent point, the closest frame from the training simulation dataset was identified based on the Euclidean distance in SPIB space, and the corresponding all-atom structure was assigned as the backmapped conformation. To prevent generated points from being mapped to structurally dissimilar regions of the reference data, a system-specific maximum-distance threshold was applied in SPIB space (Supporting Table S7). Across all four systems, more than 95% of generated samples satisfied the backmapping criterion, indicating that the large majority of TM-generated samples remained within regions represented by the training data. Generated latent points whose nearest-neighbor distance exceeded the threshold were excluded from the backmapped ensemble.

### Evaluation of generated ensembles

Generated ensembles were evaluated against the extended all-atom MD (Validation MD) trajectories. Comparisons were performed at both the latent-space and structural levels. In the SPIB latent space learned within IDPAnneal, we compared temperature-dependent probability densities and free-energy surfaces between TM-generated samples and the reference MD trajectories, assessing the extent to which the learned latent representation reproduces the underlying conformational landscape.

After backmapping to all-atom resolution, generated ensembles were further evaluated using global structural observables, such as *R_g_*, as well as local features, including residue-level secondary structure propensities. These analyses test whether IDPAnneal captures both the global redistribution of conformational populations and the local structural changes associated with temperature-dependent IDP behavior.

## Code Availability

The automated, end-to-end IDPAnneal pipeline, together with documentation and reproducible configurations, is available at https://github.com/tiwarylab/IDPAnneal.

## Data Availability

The data that support the findings of this study will be openly available. MD simulation trajectories and subsequently trained IDPAnneal models will be deposited in the Figshare database.

## Author Contributions Statement

AR: conceptualization, methodology, software, investigation, formal analysis, writing – original draft, writing – review and editing; SL: conceptualization, methodology, software, investigation, formal analysis, writing – review and editing; AA: conceptualization, methodology, software, investigation, formal analysis, writing – review and editing; PJ: writing – review and editing; PT: conceptualization, writing – review and editing, resources, supervision, project administration, funding acquisition.

## Supporting Information Available

The Supporting Information contains additional methodological details, model training procedures, supplementary analyses, figures, and tables supporting the results presented in this work.

## TOC Graphic

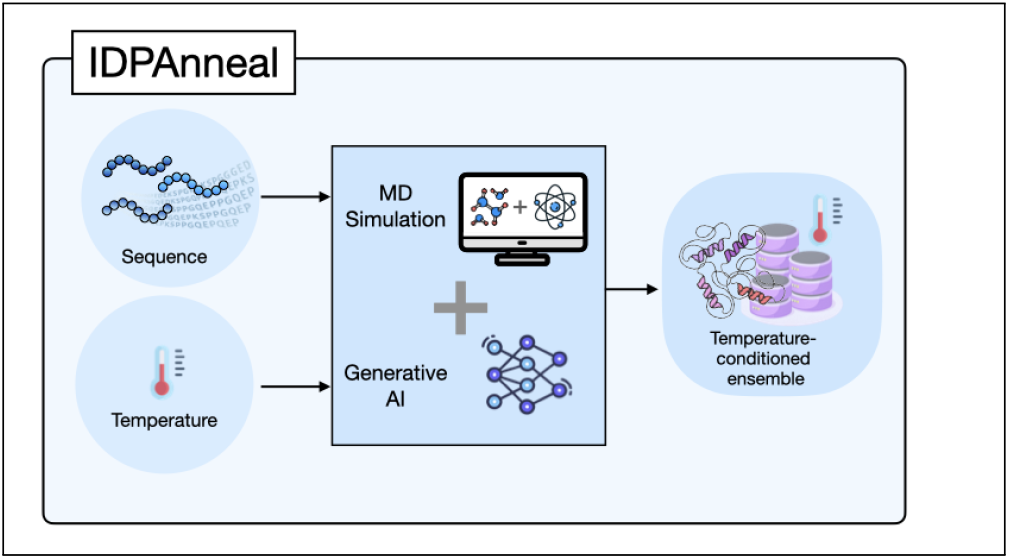

