## Supporting Information for "IDPAnneal - a physics-guided generative AI framework for temperature-dependent conformational ensembles of intrinsically disordered proteins"

* E-mail: ptiwary@umd.edu

### Simulation Details

#### Coarse-Grained MD for Initial Conformation Generation

All systems, summarized in Table S1, were simulated using CALVADOS2,[1] except TDP43 CR (aa: 310-350), for which the HPS-SS model was used to better capture its transient helical structure.[2]

CALVADOS2 simulations were performed using the CALVADOS implementation with OpenMM.[1,3] Only the IDP amino acid sequence was provided as input. Simulations were conducted at 300 K, pH 7.0, and an ionic strength of 0.15 M. Each simulation was run for 70.7 ns, with the first 0.7 ns discarded as equilibration. A total of 1,000 evenly spaced conformations were retained from the remaining 70 ns and converted to all-atom structures using cg2all.[4]

TDP43 CR was simulated using the HPS-SS model implemented in HOOMD-blue,[5] following the protocol described in the original HPS-SS study.[2] The simulation was conducted at 300 K and an ionic strength of 0.15 M for 300 ns. A total of 2,000 evenly spaced conformations were retained and converted to all-atom structures using cg2all.[4]

Table S1: **Summary of the IDP systems used in this study.** $N$ denotes the number of residues in each sequence.

| **System** | $N$ | **Sequence** |
| --- | --- | --- |
| CspM34 | 34 | CEGFKTLKEG QVVEFEIQEG KKGGQAAHVK<br>VVEC |
| IN | 57 | CFLDGIDKAQ EEHEKYHSNW RAMASDFNLP<br>PVVAKGIVAS CDKCQLKGEA MHGQVDC |
| $AAQAA_3$ | 15 | AAQAA AAQAA AAQAA |
| TDP43 CR | 41 | GMNFGAFSIN PAMMAAAQAA LQSSWGMMGM<br>LASQQNQSGP S |

#### All-Atom MD Simulations

**Initial structure, force-field choice, and system setup.** The 10 selected cluster-center structures for each system were modeled using the AMBER03ws protein force field,[6] except for $AAQAA_3$, for which AMBER03w-sc was used because it has been shown to better reproduce the helix–coil behavior of this system.[7] These force fields were selected because of their demonstrated ability to reproduce both the global dimensions and local structural properties of intrinsically disordered proteins (IDPs).[7,8] Each structure was solvated with TIP4P/2005 water[9] in a truncated octahedral box using a system-specific box size (Supporting Table S2). For all systems except $AAQAA_3$, $Na^+$ and $Cl^-$ ions were added to neutralize the system and reproduce a physiological salt concentration of 150 mM. $AAQAA_3$ was simulated without added salt. The improved ion parameters developed by Luo and Roux were used for all simulations containing ions.[10] The force fields, simulation temperatures, and salt conditions used for each system are summarized in Table S2.

Table S2: **Simulation systems, force fields, selected temperatures, salt conditions, and simulation box sizes.**

| System | Force field | Selected temperatures (K) | Salt | Box length |
| --- | --- | --- | --- | --- |
| CspM34 | AMBER03ws, TIP4P/2005 | 290, 300, 340, 380, 420, 460 | 150 mM NaCl | 5 nm |
| IN | AMBER03ws, TIP4P/2005 | 280, 300, 340, 380, 420, 460 | 150 mM NaCl | 8 nm |
| $AAQAA_3$ | AMBER03w-sc, TIP4P/2005 | 300, 320, 340, 380, 420, 460 | No added salt | 5 nm |
| TDP43 CR | AMBER03ws, TIP4P/2005 | 300, 320, 340, 360, 380, 400 | 150 mM NaCl | 9 nm |

**Simulation protocol and analysis.** Following solvation, each system was energy-minimized using the steepest-descent algorithm in GROMACS 2024.3.[11] The minimized systems were first equilibrated in the NVT ensemble at 300 K using the Nosé–Hoover thermostat with a coupling constant of 1 ps for protein, water and ions.[12] This was followed by NPT equilibration at 1 bar using the Berendsen barostat with isotropic pressure coupling and a coupling constant of 5 ps.[13]

All production simulations were performed with OpenMM 8.4.0[3] in the NVT ensemble at the selected temperatures listed in Table S2, using the Langevin middle integrator[14] with a friction coefficient of 1 $ps^{-1}$. The masses of all hydrogen atoms were increased to 1.5 amu, allowing the use of a 4 fs integration timestep. All bonds involving hydrogen atoms were constrained using the SHAKE algorithm.[15] Short-range nonbonded interactions were evaluated using a cutoff of 0.9 nm, and long-range electrostatic interactions were treated using the particle-mesh Ewald method.[16] Trajectory frames were saved every 50 ps for subsequent analysis. The radius of gyration, $R_g$, and residue-level secondary-structure assignments were calculated using MDTraj,[17] with secondary structure determined using the DSSP algorithm.[18]

For validation, the production trajectories were extended beyond the 200 ns training window. Because some trajectories terminated before reaching the nominal target length, the total accumulated validation sampling differed slightly across temperatures and systems. The aggregate sampling obtained from the 10 independent trajectories at each temperature is summarized in Supporting Table S3.

Table S3: **Aggregate validation MD sampling for each benchmark system and temperature.** Values report the total accumulated validation MD sampling across the 10 independent trajectories at each temperature. The final column gives the total validation sampling accumulated for each system.

| **System** | | **Temperature-dependent sampling** | | | | | | **Total** |
|---|---|---|---|---|---|---|---|---|
| CspM34 | T (K) | 290 | 300 | 340 | 380 | 420 | 460 | |
| | $\mu$s | 11.74 | 12.00 | 11.73 | 10.76 | 7.00 | 6.06 | **59.29** |
| IN | T (K) | 280 | 300 | 340 | 380 | 420 | 460 | |
| | $\mu$s | 15.00 | 15.00 | 14.85 | 14.35 | 12.97 | 10.38 | **82.55** |
| $AAQAA_3$ | T (K) | 300 | 320 | 340 | 380 | 420 | 460 | |
| | $\mu$s | 10.00 | 10.00 | 10.00 | 10.00 | 10.00 | 10.00 | **60.00** |
| TDP-43 CR | T (K) | 300 | 320 | 340 | 360 | 380 | 400 | |
| | $\mu$s | 10.00 | 10.00 | 10.00 | 9.43 | 9.93 | 10.00 | **59.36** |
| **All systems** | | | | | | | | **261.20** |

### AMINO Module

AMINO[19] was applied to reduce the dimensionality of the initial set of pairwise C$\alpha$ distance features while retaining the structural information required to distinguish the major conformational states. The number of distance features retained by AMINO for each system is summarized in Table S4.

Table S4: **Number of C$\alpha$ distance features retained by AMINO for each benchmark system.**

| **System** | **Number of C$\alpha$ distance features** |
|---|---|
| CspM34 | 99 |
| IN | 104 |
| $AAQAA_3$ | 62 |
| TDP43 CR | 69 |

### SPIB Module

#### SPIB hyperparameters

The system-specific lag-time and other SPIB hyperparameters used for each benchmark system are summarized in Table S5.

Table S5: **SPIB hyperparameters used for each benchmark system.**

| System | Learning rate | $\beta$ weight | Encoder neurons | Decoder neurons | Lag time | Batch size | Convergence threshold |
|---|---|---|---|---|---|---|---|
| CspM34 | $1 \times 10^{-3}$ | $1 \times 10^{-2}$ | 64 | 64 | 7.5 ns | 128 | 0.05 |
| IN | $1 \times 10^{-4}$ | $1 \times 10^{-4}$ | 64 | 128 | 5 ns | 128 | 0.01 |
| $\mathrm{AAQAA}_3$ | $1 \times 10^{-4}$ | $1 \times 10^{-4}$ | 32 | 128 | 250 ps | 256 | 0.005 |
| TDP43 CR | $1 \times 10^{-4}$ | $1 \times 10^{-4}$ | 64 | 128 | 5 ns | 128 | 0.005 |

l

### ThermoMaps Model Hyperparameters

The hyperparameters used to train the thermodynamic map (TM) model for each benchmark system are summarized in Table S6.

Table S6: **TM hyperparameters used for each benchmark system.**

| System | Scaled temperature | Epochs | Train batch size | Learning rate | Diffusion timesteps | Generated samples | Sampling batch size |
|---|---|---|---|---|---|---|---|
| CspM34 | 1–15 | 50 | 256 | $1 \times 10^{-4}$ | 100 | 100000 | 250 |
| IN | 1–15 | 30 | 256 | $1 \times 10^{-4}$ | 200 | 100000 | 250 |
| $\mathrm{AAQAA}_3$ | 1–100 | 50 | 64 | $1 \times 10^{-4}$ | 200 | 100000 | 250 |
| TDP43 CR | 1–10 | 50 | 512 | $1 \times 10^{-4}$ | 100 | 100000 | 250 |

Before TM training, the combined multi-temperature SPIB latent distribution was standardized to zero mean and unit variance. In the TM, temperature is controlled through the variance of a zero-mean Gaussian prior. The physical training temperatures were therefore min–max scaled so that the lowest temperature corresponded to a prior variance of 1 and the highest to $T_{\mathrm{max}}$, with intermediate temperatures mapped accordingly. We selected $T_{\mathrm{max}}$ separately for each system based on the temperature-dependent changes in the geometry of the SPIB distributions obtained from the training MD. Systems showing larger changes in the latent-space distribution across temperature were assigned a broader scaled-temperature range, whereas systems with more modest temperature dependence were assigned a narrower range.

### Atomistic Backmapping

Generated TM samples were mapped to the nearest training configuration in SPIB space. To avoid assigning generated points to structurally dissimilar reference configurations, a system-specific maximum nearest-neighbor distance was applied. The thresholds and resulting acceptance statistics are summarized in Table S7. Across all systems, more than 95% of generated samples were retained, indicating that most TM-generated configurations remained within the regions of SPIB space represented by the training data.

Table S7: **Backmapping parameters and acceptance statistics.** For each system, $10^5$ configurations were generated per temperature and retained only if the distance in SPIB latent space to the nearest reference configuration was below the system-specific threshold. Accepted samples are reported as the mean number retained per temperature, averaged across temperatures; uncertainties denote the standard error across three independently trained IDPAnneal models.

| **System** | **Distance cutoff** | **Accepted / T** | **Accepted (%)** |
| :--- | ---: | ---: | ---: |
| CspM34 | 0.01 | 95,328 ± 166 | 95.33 ± 0.17 |
| IN | 0.01 | 96,066 ± 1,004 | 96.07 ± 1.00 |
| $AAQAA_3$ | 0.10 | 99,866 ± 78 | 99.87 ± 0.08 |
| TDP-43 CR | 0.01 | 96,753 ± 548 | 96.75 ± 0.55 |

### Structural Properties of Metastable States

Table S8: **Structural properties of the IN metastable states.** Reported values are the state-averaged radius of gyration ($R_g$), end-to-end distance ($R_{ee}$), and coil, $\alpha$-helix, and $\beta$-sheet fractions ($f_c$, $f_\alpha$, and $f_\beta$), averaged over the 13 temperatures spanning 280–460 K at which each state is populated. States are ordered by population at 280 K. Uncertainties denote the standard error across three independently trained IDPAnneal models.

| **State** | $R_g$ **(nm)** | $R_{ee}$ **(nm)** | $f_c$ | $f_\alpha$ | $f_\beta$ |
| --- | --- | --- | --- | --- | --- |
| S1 | 1.979 ± 0.002 | 3.225 ± 0.002 | 0.903 ± 0.001 | 0.041 ± 0.000 | 0.012 ± 0.000 |
| S2 | 2.802 ± 0.022 | 3.268 ± 0.052 | 0.961 ± 0.002 | 0.016 ± 0.002 | 0.001 ± 0.000 |
| S3 | 1.340 ± 0.005 | 3.217 ± 0.030 | 0.601 ± 0.002 | 0.304 ± 0.003 | 0.006 ± 0.001 |
| S4 | 1.612 ± 0.008 | 3.922 ± 0.057 | 0.884 ± 0.005 | 0.060 ± 0.002 | 0.041 ± 0.004 |
| S5 | 2.181 ± 0.027 | 2.737 ± 0.076 | 0.921 ± 0.009 | 0.038 ± 0.006 | 0.031 ± 0.003 |
| S6 | 1.273 ± 0.005 | 2.928 ± 0.038 | 0.449 ± 0.004 | 0.444 ± 0.003 | 0.000 ± 0.000 |
| S7 | 1.555 ± 0.010 | 3.773 ± 0.041 | 0.894 ± 0.004 | 0.069 ± 0.001 | 0.024 ± 0.003 |
| S8 | 1.720 ± 0.014 | 3.646 ± 0.131 | 0.786 ± 0.013 | 0.091 ± 0.011 | 0.113 ± 0.008 |
| S9 | 1.525 ± 0.012 | 3.040 ± 0.077 | 0.846 ± 0.004 | 0.109 ± 0.003 | 0.001 ± 0.000 |

Table S9: **Structural properties of the TDP-43 CR metastable states.** Reported values are the state-averaged radius of gyration ($R_g$), end-to-end distance ($R_{ee}$), and coil, $\alpha$-helix, and $\beta$-sheet fractions ($f_c$, $f_\alpha$, and $f_\beta$), averaged over the 11 temperatures spanning 300–400 K at which each state is populated. States are ordered by population at 300 K. $R_g$ and $R_{ee}$ are calculated over the full chain, whereas secondary-structure fractions are evaluated over residues 320–335. Uncertainties denote the standard error across three independently trained IDPAnneal models.

| **State** | $R_g$ **(nm)** | $R_{ee}$ **(nm)** | $f_c$ | $f_\alpha$ | $f_\beta$ |
| --- | --- | --- | --- | --- | --- |
| S1 | 1.535 ± 0.002 | 3.281 ± 0.003 | 0.792 ± 0.001 | 0.117 ± 0.001 | 0.012 ± 0.000 |
| S2 | 1.519 ± 0.002 | 3.461 ± 0.006 | 0.325 ± 0.002 | 0.616 ± 0.003 | 0.005 ± 0.000 |
| S3 | 1.287 ± 0.001 | 2.736 ± 0.004 | 0.448 ± 0.001 | 0.473 ± 0.001 | 0.005 ± 0.000 |
| S4 | 1.358 ± 0.002 | 2.799 ± 0.011 | 0.270 ± 0.002 | 0.676 ± 0.002 | 0.001 ± 0.000 |
| S5 | 1.262 ± 0.010 | 1.590 ± 0.069 | 0.181 ± 0.009 | 0.779 ± 0.007 | 0.000 ± 0.000 |
| S6 | 1.159 ± 0.012 | 2.712 ± 0.064 | 0.863 ± 0.015 | 0.086 ± 0.012 | 0.013 ± 0.001 |
| S7 | 1.197 ± 0.008 | 2.928 ± 0.107 | 0.885 ± 0.010 | 0.000 ± 0.000 | 0.002 ± 0.000 |
| S8 | 1.076 ± 0.004 | 2.636 ± 0.037 | 0.433 ± 0.012 | 0.556 ± 0.011 | 0.000 ± 0.000 |

### Computational cost of the IDPAnneal workflow

Table S10: **Computational cost of the IDPAnneal workflow compared with extended validation MD.** Computational costs are reported for IN (57 aa) using a single NVIDIA Tesla V100-SXM2-32GB GPU. Training MD comprised 200 ns simulations from each of 10 initial conformations at six temperatures, whereas validation MD extended the same trajectories to 1.5 $\mu$s. The total-cost comparison includes training MD, while the post-training comparison excludes the common initial 200 ns sampling from both approaches.

| Stage | Step | Equivalent single-GPU time | GPU-h |
|---|---|---:|---:|
| Initial conformational pool | CGMD | $\sim$5 min | 0.08 |
| | AF2-rMSA | $\sim$11.7 min | 0.19 |
| Training data generation | Training MD (200 ns $\times$ 6 temperatures $\times$ 10 conformations) | $\sim$25.2 GPU-days | 605.30 |
| Thermodynamic learning | AMINO | $\sim$13.8 min | 0.23 |
| | SPIB training | $\sim$43.1 min | 0.72 |
| | TM training | $\sim$50 min | 0.83 |
| Ensemble generation | TM generation (100,000 samples per temperature; 6 temperatures) | $\sim$300 min | 5.00 |
| *Complete workflow comparison* | | | |
| **IDPAnneal** | | $\sim$**25.5 GPU-days** | **612.4** |
| Extended validation MD (82.5 $\mu$s sampled) | | $\sim$173.5 GPU-days | 4163.8 |
| **Total computational cost reduction** | | | $\sim$**6.8**$\times$ |
| *Comparison beyond the common 200 ns training MD* | | | |
| **IDPAnneal excluding training MD** | | $\sim$**0.3 GPU-days** | **7.1** |
| Additional validation MD (70.5 $\mu$s) | | $\sim$148.3 GPU-days | 3558.5 |
| **Computational cost reduction beyond training MD** | | | $\sim$**504**$\times$ |

### Supporting Figures

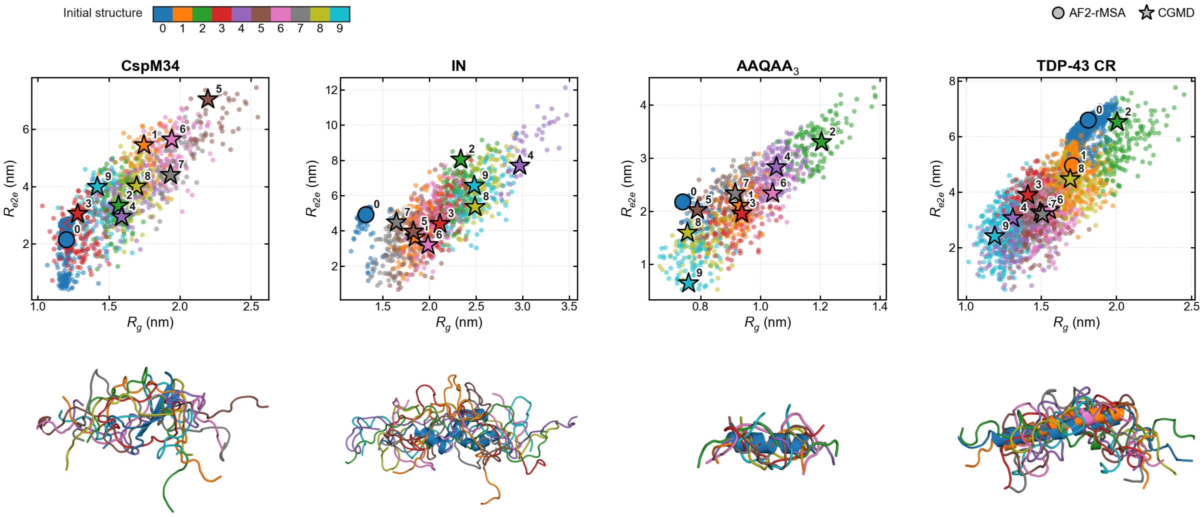



Figure S1: **Selection and structural diversity of initial conformations for multi-temperature all-atom MD simulations.** Candidate structures for CspM34, IN, $AAQAA_3$, and TDP43 CR are projected in radius-of-gyration ($R_g$)–end-to-end distance ($R_{ee}$) space. The 10 selected initial structures for each system are highlighted and numbered 0–9, with circles indicating structures obtained from AF2-rMSA and stars indicating structures obtained from CGMD (CALVADOS2/HPS-SS). Colors denote the corresponding initial-structure index. The selected atomistic conformations are shown beneath each projection, illustrating the structural diversity of the starting configurations used for all-atom MD simulations.

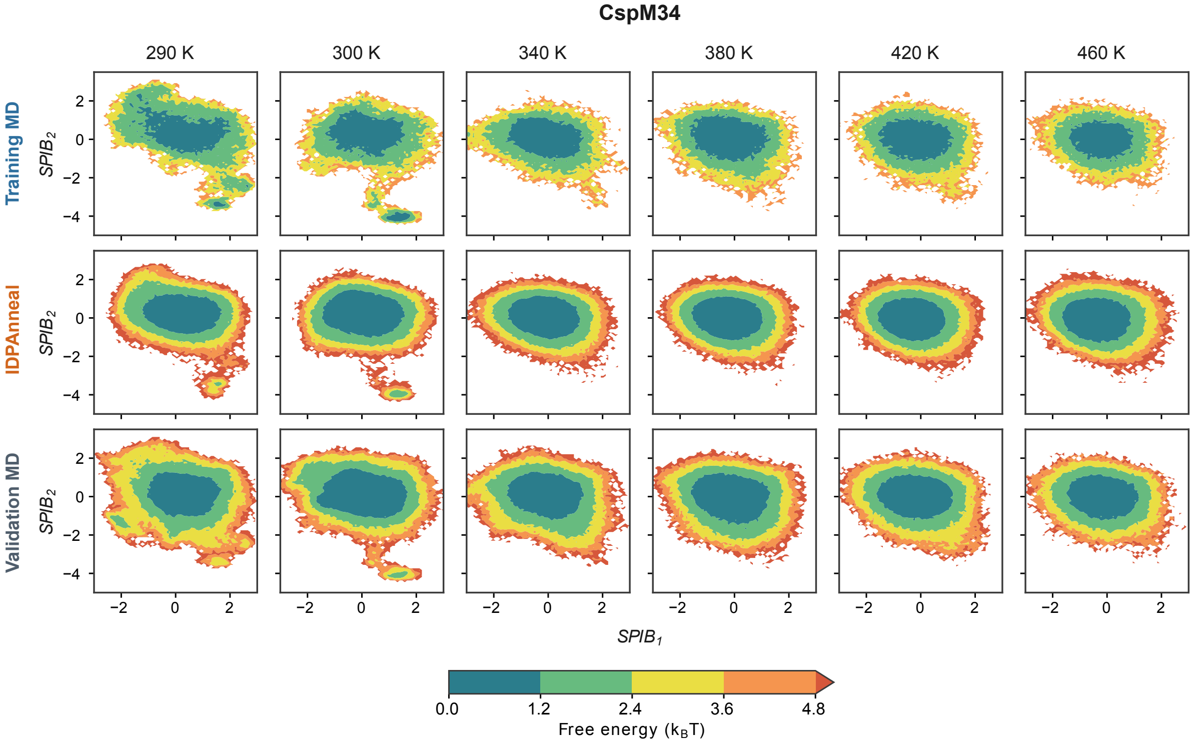


Figure S2: **Temperature-dependent free-energy landscapes for CspM34.** Free-energy landscapes in the learned SPIB latent space are shown at six temperatures (290, 300, 340, 380, 420, and 460 K). Columns correspond to temperature, and rows show the landscapes obtained from the 200 ns Training MD trajectories (top), IDPAnneal-generated ensembles (middle), and Validation MD trajectories projected onto the same SPIB latent space (bottom).

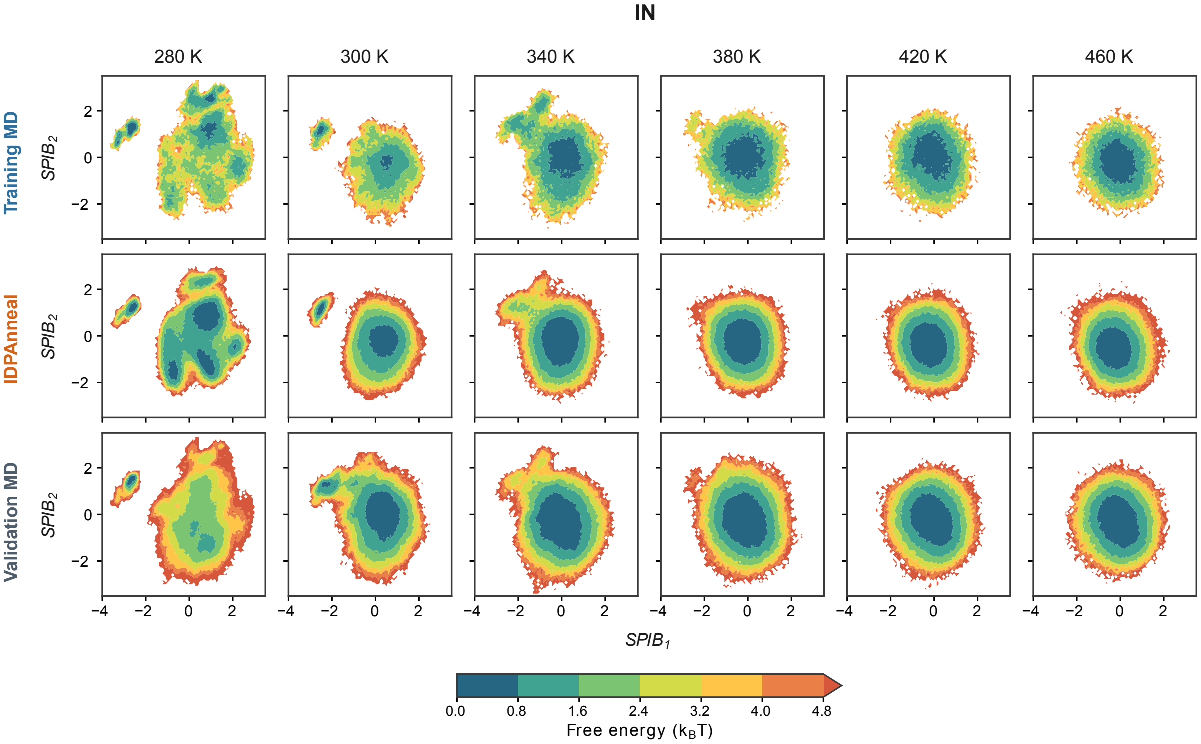


Figure S3: **Temperature-dependent free-energy landscapes for IN.** Free-energy landscapes in the learned SPIB latent space are shown at six temperatures (280, 300, 340, 380, 420, and 460 K). Columns correspond to temperature, and rows show the landscapes obtained from the 200 ns Training MD trajectories (top), IDPAnneal-generated ensembles (middle), and Validation MD trajectories projected onto the same SPIB latent space (bottom).

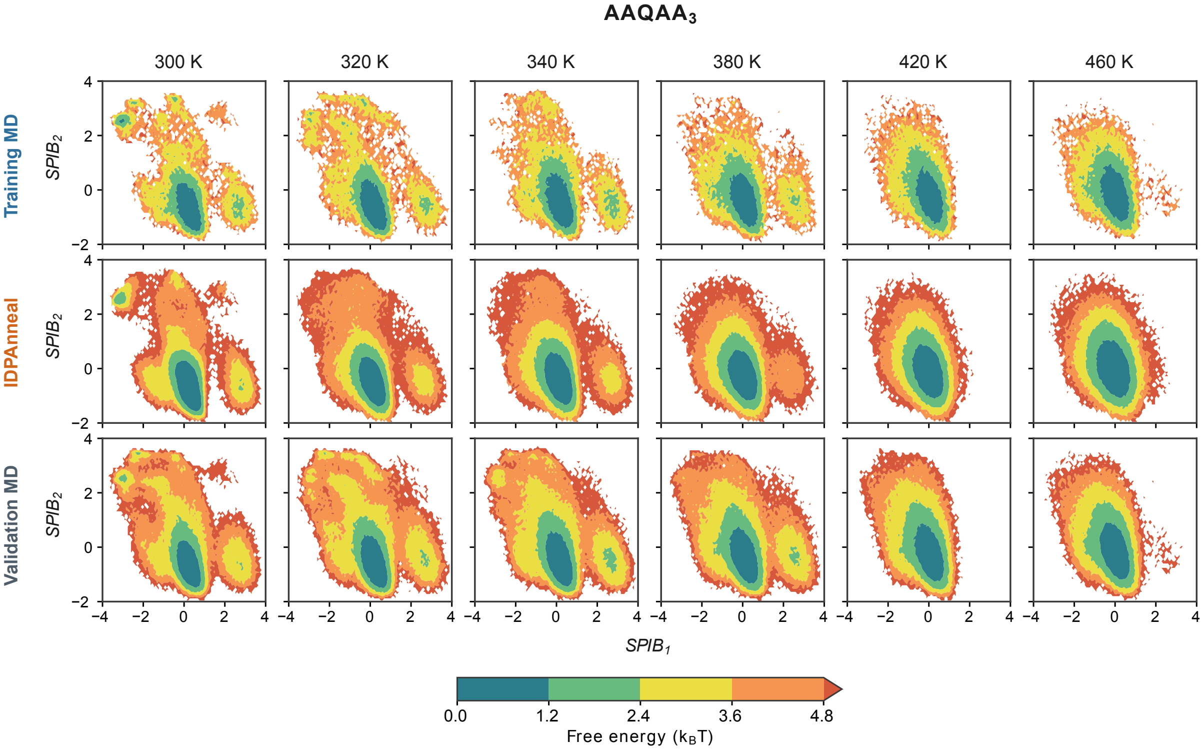


Figure S4: **Temperature-dependent free-energy landscapes for $AAQAA_3$.** Free-energy landscapes in the learned SPIB latent space are shown at six temperatures (300, 320, 340, 380, 420, and 460 K). Columns correspond to temperature, and rows show the landscapes obtained from the 200 ns Training MD trajectories (top), IDPAnneal-generated ensembles (middle), and Validation MD trajectories projected onto the same SPIB latent space (bottom).

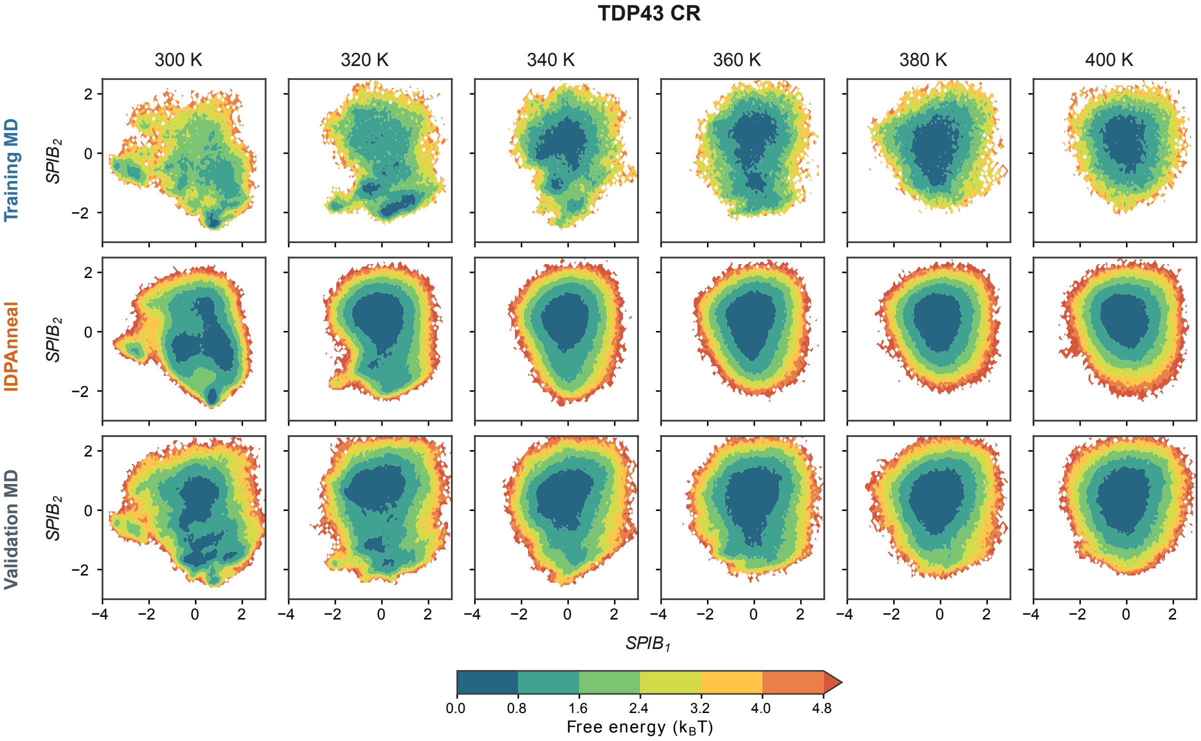


Figure S5: **Temperature-dependent free-energy landscapes for TDP43 CR.** Free-energy landscapes in the learned SPIB latent space are shown at six temperatures (300, 320, 340, 360, 380, and 400 K). Columns correspond to temperature, and rows show the landscapes obtained from the 200 ns Training MD trajectories (top), IDPAnneal-generated ensembles (middle), and Validation MD trajectories projected onto the same SPIB latent space (bottom).

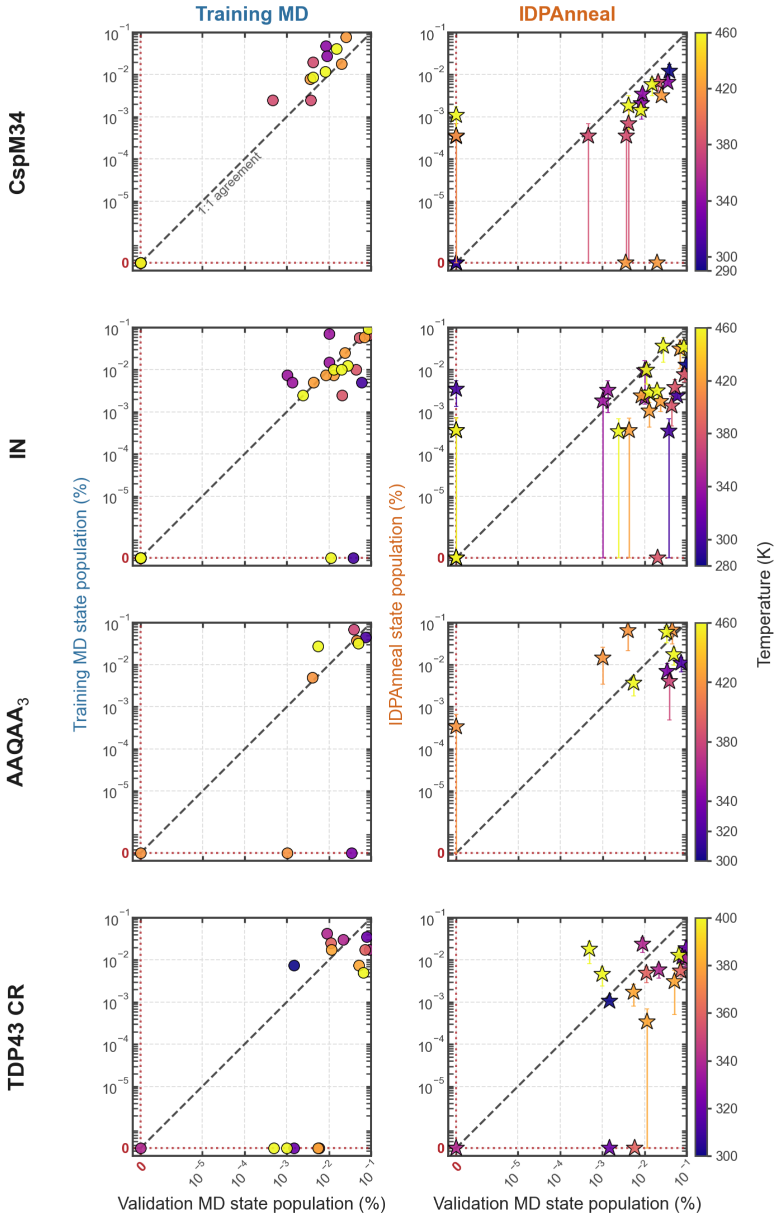


Figure S6: **State-population agreement in the low-population regime.** Metastable-state populations from the short training MD (left) and IDPAnneal (right) are compared with those from the extended validation MD for CspM34, IN, $AAQAA_3$, and TDP43 CR across temperatures. Each point represents one metastable state at a given temperature, with color indicating temperature; the dashed line denotes perfect agreement ($y = x$). Logarithmic axes resolve low-population states, while zero populations are displayed along the red axes. Points on the horizontal red axis correspond to states populated in validation MD but not observed at that temperature in the training MD or IDPAnneal ensemble, whereas points on the vertical red axis correspond to states populated in the training MD or IDPAnneal ensemble but not observed in validation MD. Error bars for IDPAnneal denote $\pm 1$ SEM across three independently trained seeds.

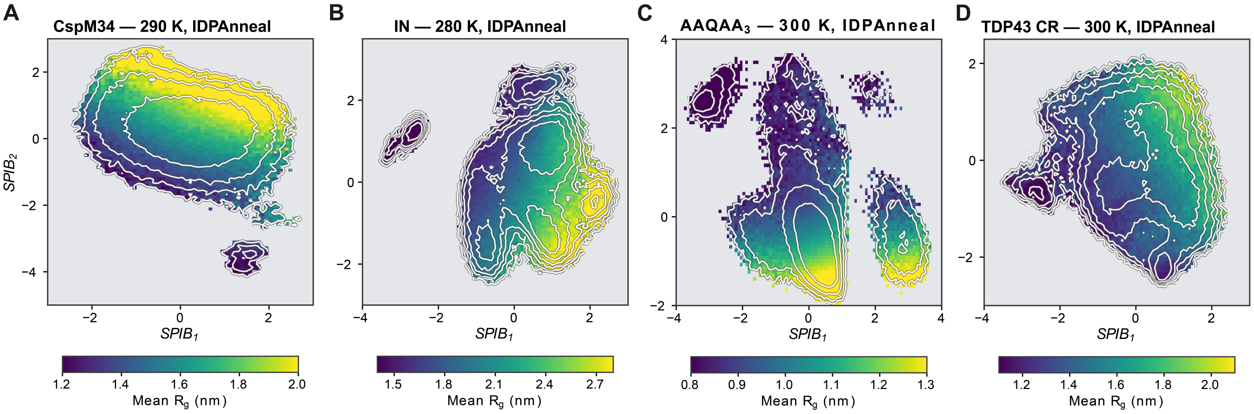


Figure S7: **Radius of gyration projected onto the SPIB latent landscapes.** Radius of gyration ($R_g$) values from the IDPAnneal-generated ensembles for (A) CspM34, (B) IN, (C) $AAQAA_3$, and (D) TDP43 CR are projected onto their respective SPIB latent spaces. Colors indicate the mean $R_g$ associated with each region of the latent space, while contours show the corresponding free-energy landscapes.

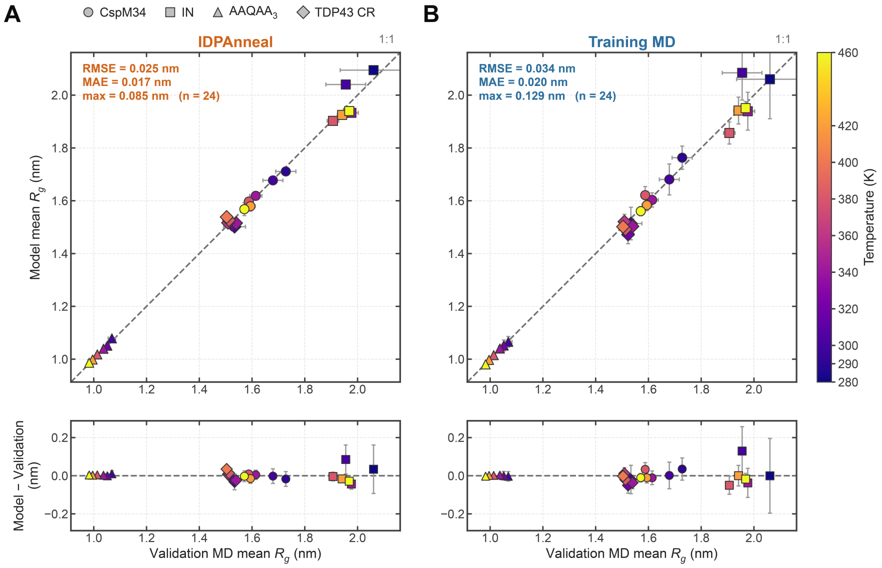


Figure S8: **Agreement of mean radius of gyration with extended validation MD across all systems and temperatures.** Mean $R_g$ from **(A)** IDPAnneal and **(B)** short training MD is compared with the corresponding validation-MD mean $R_g$ across 24 system–temperature combinations. Marker shape denotes the benchmark system and color denotes temperature; the dashed line indicates perfect agreement ($y = x$). Error bars denote $\pm 1$ SEM across independent trajectories for training and validation MD and across three independently trained seeds for IDPAnneal. Insets report the RMSE, mean absolute error (MAE), and maximum absolute deviation from validation MD. Lower panels show the corresponding residuals (model − validation MD), with the dashed horizontal line indicating zero error.

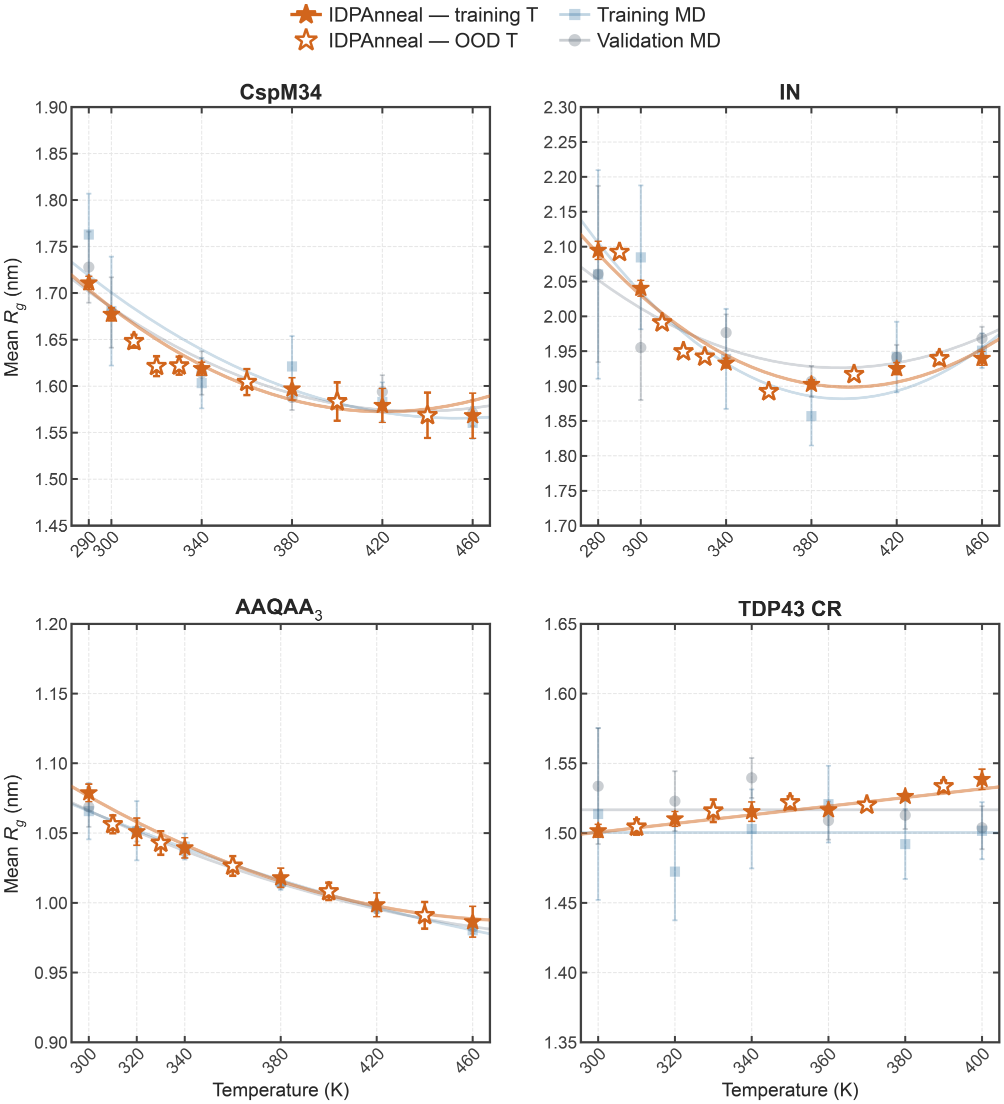


Figure S9: **IDPAnneal interpolates temperature-dependent global dimensions at temperatures not used for training.** Mean radius of gyration ($R_g$) as a function of temperature for CspM34, IN, $AAQAA_3$, and TDP43 CR. Filled orange stars denote IDPAnneal predictions at training temperatures, whereas open orange stars denote predictions at unseen intermediate temperatures. Training MD (blue squares) and extended validation MD (slate circles) are shown at the simulated temperatures for reference. Error bars denote $\pm 1$ SEM across independent trajectories for training and validation MD and across three independently trained seeds for IDPAnneal. The IDPAnneal predictions vary smoothly between training temperatures and preserve the temperature-dependent $R_g$ trends observed in the validation MD.

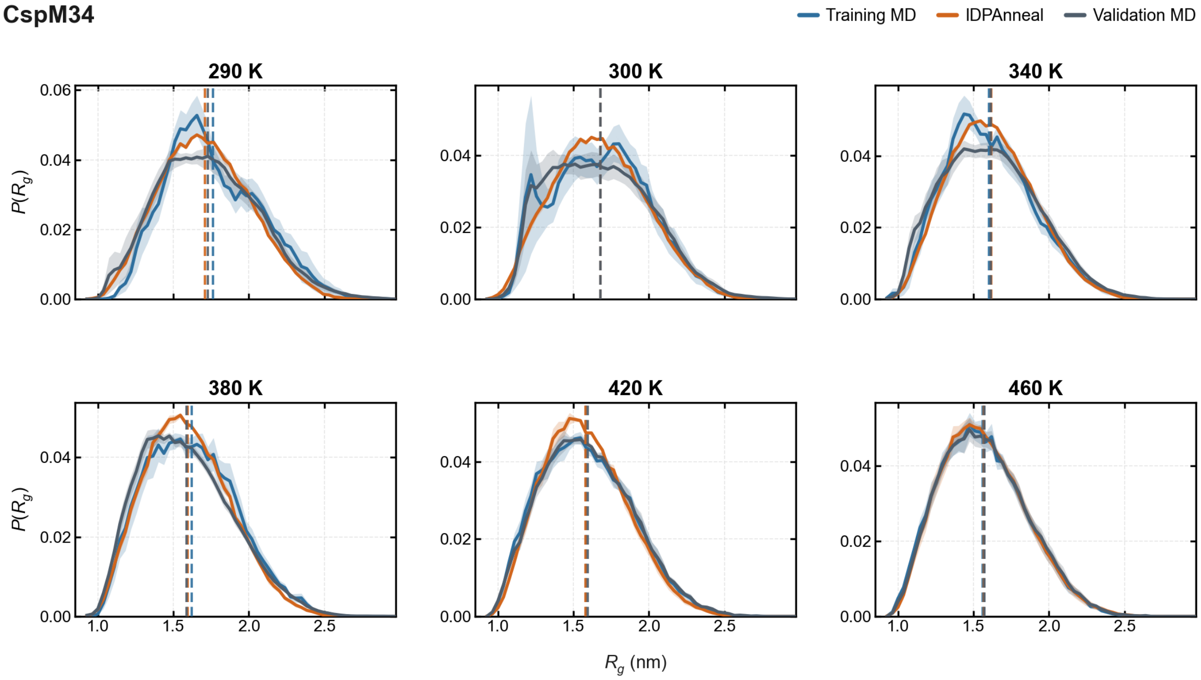


Figure S10: **Temperature-dependent radius-of-gyration distributions for CspM34.** Probability distributions of the radius of gyration, $P(R_g)$, are shown across the training temperatures for the Training MD, IDPAnneal-generated ensembles, and Validation MD. Solid lines show the mean distributions. Shaded regions indicate the standard error of the mean (SEM) across trajectories for the Training MD and Validation MD, and across three independently trained IDPAnneal seeds for the IDPAnneal-generated ensembles, at each temperature. Dashed vertical lines mark the corresponding mean $R_g$ values.

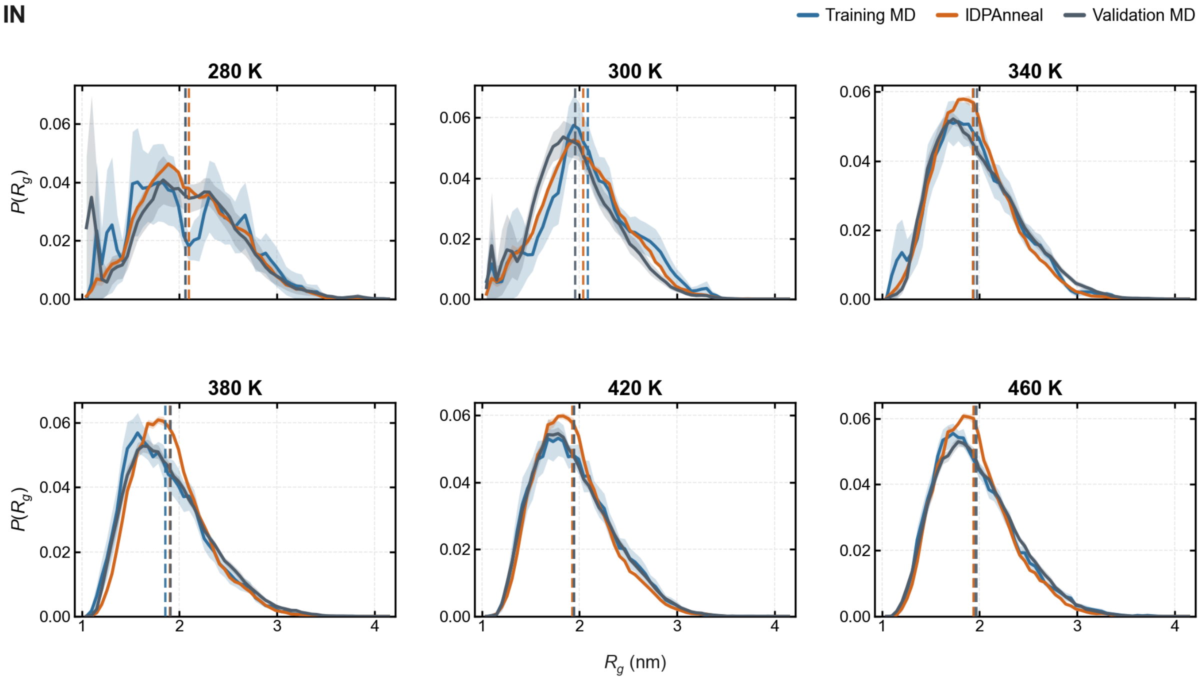


Figure S11: **Temperature-dependent radius-of-gyration distributions for IN.** Probability distributions of the radius of gyration, $P(R_g)$, are shown across the training temperatures for the Training MD, IDPAnneal-generated ensembles, and Validation MD. Solid lines show the mean distributions. Shaded regions indicate the standard error of the mean (SEM) across trajectories for the Training MD and Validation MD, and across three independently trained IDPAnneal seeds for the IDPAnneal-generated ensembles, at each temperature. Dashed vertical lines mark the corresponding mean $R_g$ values.

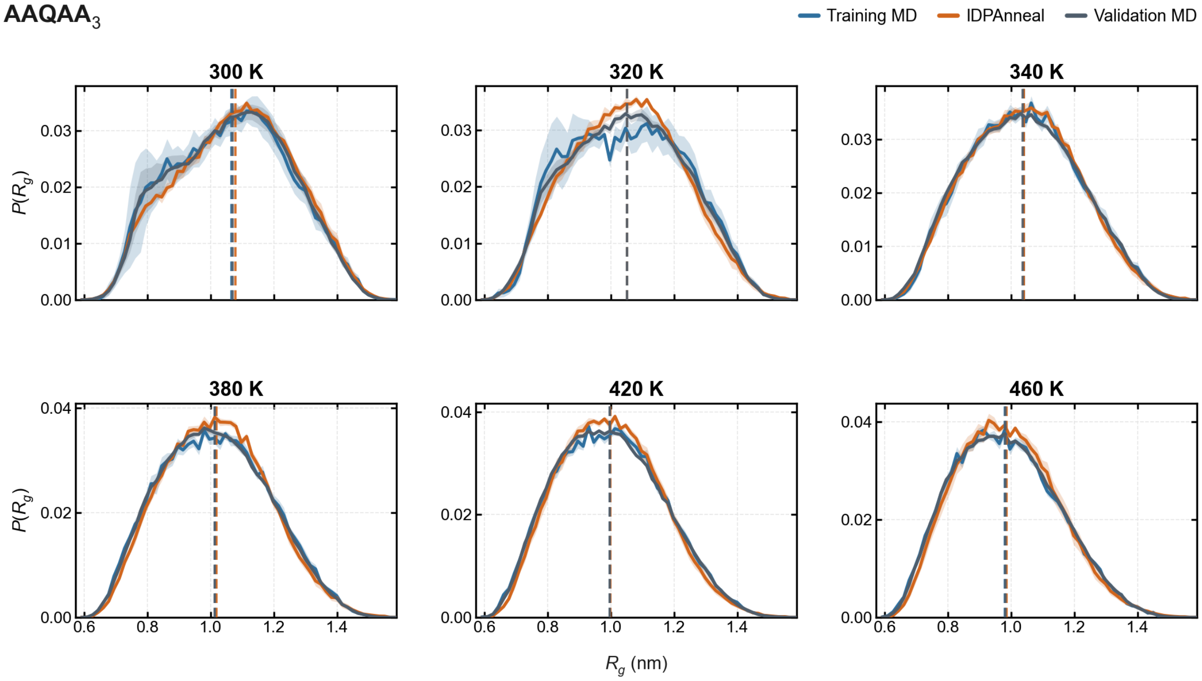


Figure S12: **Temperature-dependent radius-of-gyration distributions for AAQAA$_3$.** Probability distributions of the radius of gyration, $P(R_g)$, are shown across the training temperatures for the Training MD, IDPAnneal-generated ensembles, and Validation MD. Solid lines show the mean distributions. Shaded regions indicate the standard error of the mean (SEM) across trajectories for the Training MD and Validation MD, and across three independently trained IDPAnneal seeds for the IDPAnneal-generated ensembles, at each temperature. Dashed vertical lines mark the corresponding mean $R_g$ values.

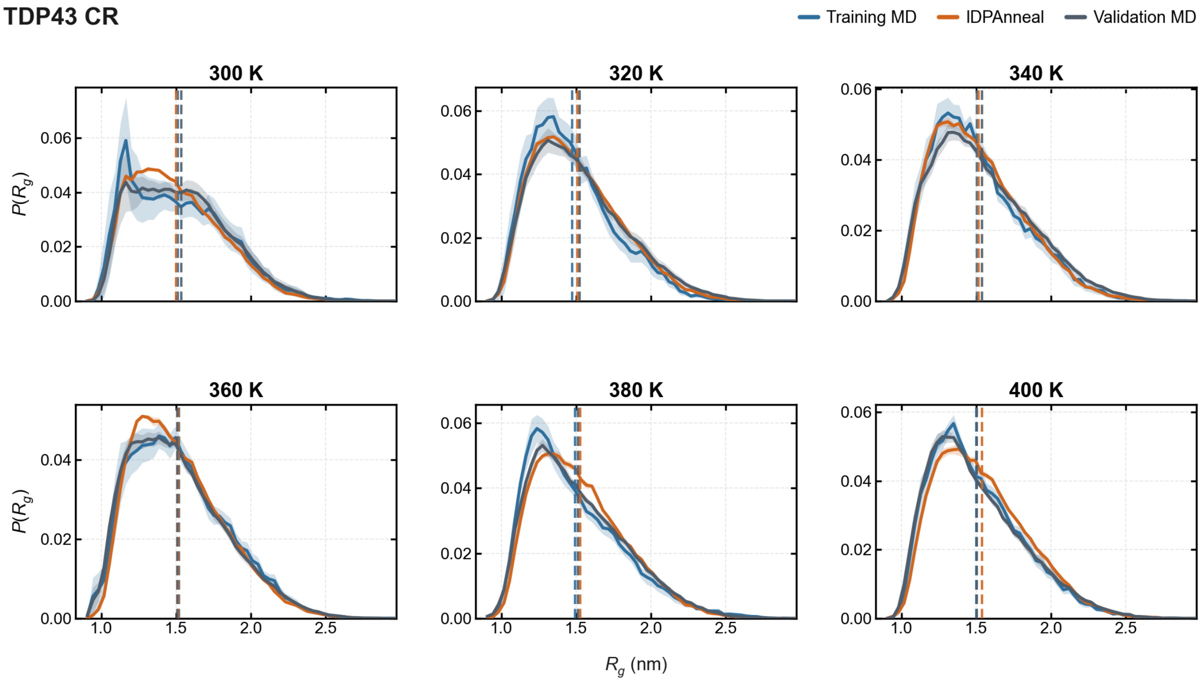


Figure S13: **Temperature-dependent radius-of-gyration distributions for TDP43 CR.** Probability distributions of the radius of gyration, $P(R_g)$, are shown across the training temperatures for the Training MD, IDPAnneal-generated ensembles, and Validation MD. Solid lines show the mean distributions. Shaded regions indicate the standard error of the mean (SEM) across trajectories for the Training MD and Validation MD, and across three independently trained IDPAnneal seeds for the IDPAnneal-generated ensembles, at each temperature. Dashed vertical lines mark the corresponding mean $R_g$ values.

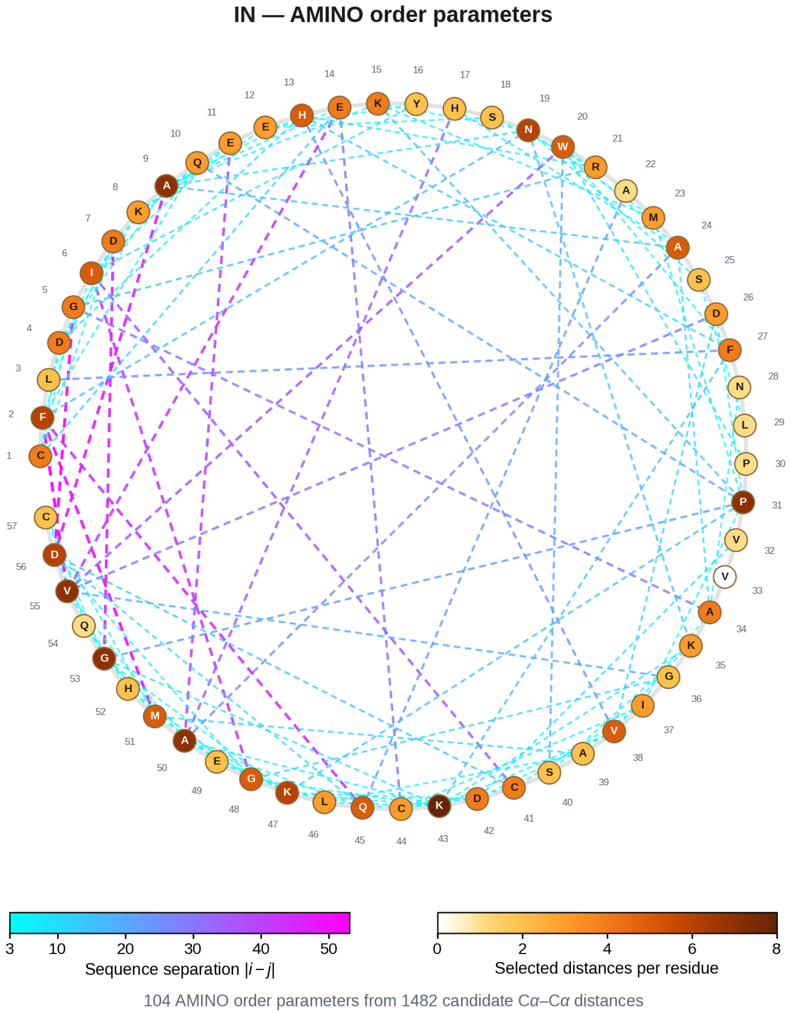


Figure S14: **AMINO-selected order parameters for IN represented as a residue network.** The 57 residues of IN are arranged on a circle in sequence order and labelled by one-letter amino-acid code, with residue numbers shown outside the ring. Each dashed chord represents one of the 104 C$\alpha$–C$\alpha$ distances selected by AMINO from the candidate feature set. Chord color denotes sequence separation, $|i-j|$, such that shorter-range contacts lie closer to the perimeter whereas longer-range distances span the interior of the network. Node color indicates the number of AMINO-selected distances involving each residue. The initial feature set contained all 1,596 residue pairs, of which 1,482 satisfied the coefficient-of-variation criterion ($\sigma/\mu \geq 0.13$) and were subsequently passed to AMINO. The final 104 selected order parameters span sequence separations of 3–53 residues and involve 56 of the 57 residues; residue V33 is not included in any selected distance.

(8) Zerze, G. H.; Zheng, W.; Best, R. B.; Mittal, J. Evolution of all-atom protein force

fields to improve local and global properties. *The journal of physical chemistry letters* **2019**, *10*, 2227–2234.

(17) McGibbon, R. T.; Beauchamp, K. A.; Harrigan, M. P.; Klein, C.; Swails, J. M.; Hernández, C. X.; Schwantes, C. R.; Wang, L.-P.; Lane, T. J.; Pande, V. S. MDTraj:

a modern open library for the analysis of molecular dynamics trajectories. *Biophysical journal* **2015**, *109*, 1528–1532.

(18) Kabsch, W.; Sander, C. Dictionary of protein secondary structure: pattern recognition of hydrogen-bonded and geometrical features. *Biopolymers: Original Research on Biomolecules* **1983**, *22*, 2577–2637.

(19) Ravindra, P.; Smith, Z.; Tiwary, P. Automatic mutual information noise omission (AMINO): generating order parameters for molecular systems. *Molecular Systems Design & Engineering* **2020**, *5*, 339–348.
